# A Bayesian inference framework for trait-dependent punctuated evolution reveals geographic variation in Indo-European lexical change

**DOI:** 10.64898/2026.12.16.774356

**Authors:** Ewan Ciuffi, Balthasar Bickel, Timothy G. Vaughan, Tanja Stadler

## Abstract

Evolutionary change can be concentrated at lineage splits, a pattern known as punctuated evolution. Existing phylogenetic inference models can separate this discontinuous change from gradual evolution, but assume punctuational burst sizes follow the same distribution across lineages, irrespective of ecological or demographic context. Here we extend one such model so that diversification rates can vary through time and, together with burst-size distributions, depend on a discrete lineage type (trait). We implement and validate the model within the Bayesian inference platform BEAST 2, making it accessible to a broad user community. Applying it to basic vocabulary from 161 Indo-European languages, we test whether terrain ruggedness, which can reduce contact between newly separated communities, is associated with larger bursts of lexical change at language splits, independent of branching and extinction rates. We estimate that mean burst size is substantially larger in high-ruggedness lineages than in low-ruggedness lineages, a pattern that holds across a range of sensitivity analyses, whereas evidence for differences in net diversification and lineage turnover is less conclusive. Overall, our findings indicate that rugged terrain amplifies punctuated lexical change at language splits, consistent with reduced contact accelerating divergence between newly separated communities.

## 1 Introduction

Evolutionary change can accumulate gradually along lineages or be concentrated around the events at which lineages split [1, 2]. Phylogenetic comparative studies have found such punctuational contributions in gene sequences [3–5], in morphology [6, 7] and in the basic vocabulary of human languages [8].

Modelling punctuated evolution is not straightforward [9]. An apparent association between character divergence and the number of branching events can also arise when rates of character evolution and lineage diversification vary together across a tree [10, 11]. However, models that explicitly separate gradual change along branches from bursts of change at branching events can disentangle these contributions within a single probabilistic framework [7, 12, 13], complementing models of pulsed trait evolution in which jumps can occur anywhere along a branch [14].

Several distinct processes can concentrate change around a split [15] (figure 1). Although these mechanisms differ in cause, they leave the same phylogenetic signature: excess change at branching events. Each also predicts that burst size depends on the conditions of the split, such as the amount of continued contact, the size of the founding group or the strength of social boundary-marking. Because descendants often inherit these conditions, burst-size distributions can vary systematically across the tree.

**Figure 1:**
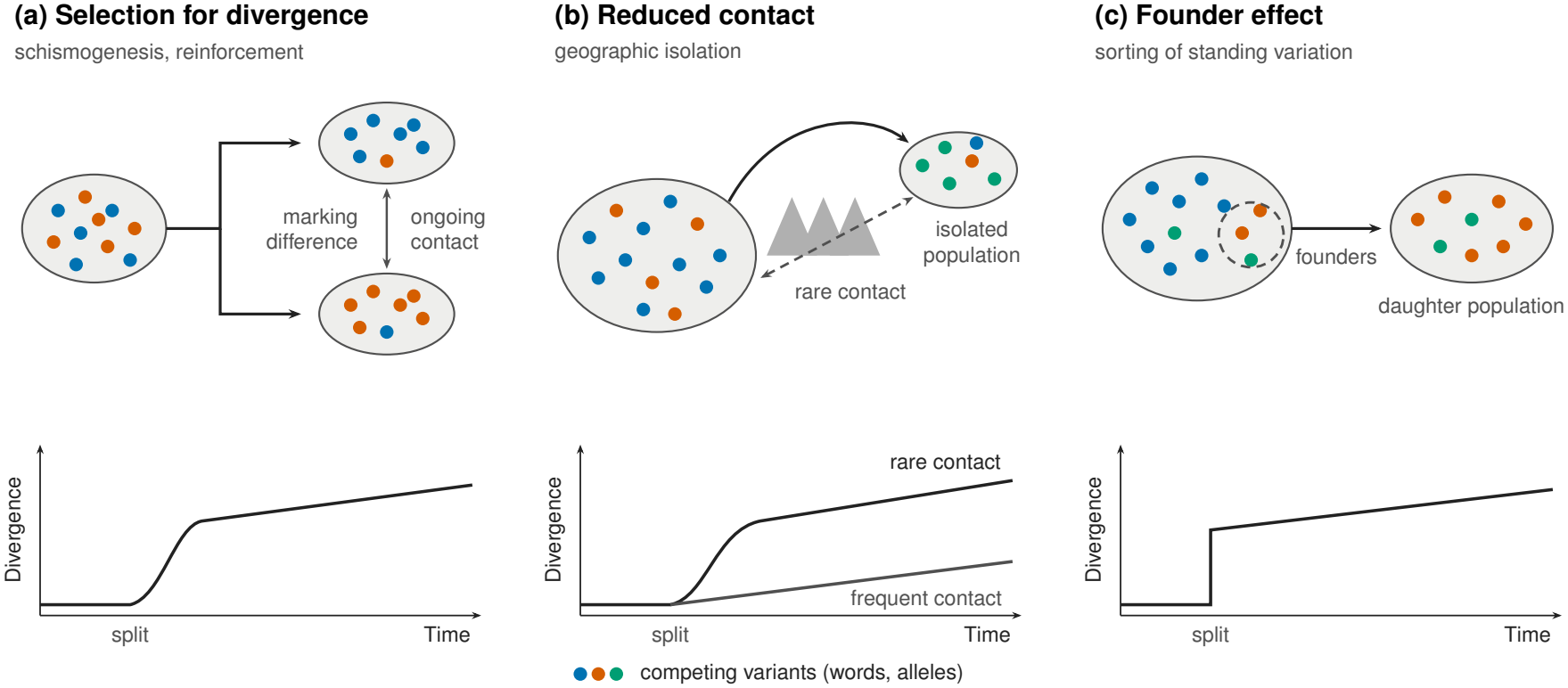
Three processes that generate rapid changes around the time of a lineage split. Coloured dots represent competing variants (words, alleles) within populations (grey ellipses); the lower panels show divergence between the daughter lineages through time. (a) Selection for divergence: while the new groups remain in contact, differences are actively accentuated during an intermediate phase, as in reinforcement or schismogenesis. (b) Reduced contact: an isolated population diverges rapidly when contact with its parent becomes rare, but little when contact remains frequent. (c) Founder effect: a small founding group carries a biased sample of standing variation, so the daughter population differs from the moment of separation.

In the first mechanism, the newly separated groups experience a transient phase of selection for divergence while they remain in contact (figure 1a). In biology this is reinforcement, in which selection against hybridisation strengthens divergence between incipient species in sympatry [16]. Its cultural counterpart is schismogenesis, the accentuation of differences between groups in contact [17], seen in language as the marking of social boundaries [18, 19]. In the second, divergence is governed by the rate of contact between newly separated populations (figure 1b). Contact and gene flow homogenise populations and oppose local differentiation [20], so an isolated population can diverge rapidly once contact falls; likewise, speech communities that lose contact with the parent variety accumulate changes independently [21]. In the third, a small founding group carries a biased sample of the standing variation in its parent population, so that the daughter population differs from the outset and subsequent drift can reinforce these differences (figure 1c) [22]. Words behave like alleles in this respect: synonyms that coexist in a speech community can be lost or fixed by drift during transmission [23], smaller speech communities can change faster [24], and a linguistic founder effect was among the explanations originally proposed for punctuational bursts in vocabulary [8]. Furthermore, isolation and small founding size together make up the peripatric model of speciation [22], which Eldredge and Gould [1] took as the mode of speciation underlying punctuated equilibria.

For human languages, the physical terrain may shape these conditions. Terrain ruggedness has been reported as a cross-continental correlate of linguistic diversity [25], and mountainous regions such as the Caucasus host exceptionally fragmented language distributions [26, 27]. Whether this represents a general pattern is debated, however. In global analyses that account for population size, terrain ruggedness explains considerably less variation in language density than climate [28], and climate likewise predicts language diversity more strongly than terrain does [29]. Even so, the geographic and social isolation fostered by complex terrain is linked to faster lexical change [30] and greater linguistic differentiation [31–33]. Crucially, much of this evidence rests on present-day distributions of linguistic diversity rather than on the processes that generated them. Such cross-sectional correlations cannot easily determine whether rugged terrain promotes diversity by accelerating the rate at which languages split, by increasing the amount of lexical change that accompanies each split, or both. With respect to this second possibility, the mechanisms in figure 1 make distinct predictions. If rugged terrain reduces contact between newly separated speech communities (figure 1b) or favours small founding populations (figure 1c), splits in rugged terrain should be accompanied by larger punctuational bursts of lexical replacement than splits elsewhere. By contrast, selection for divergence (figure 1a) acts while the groups remain in contact and does not by itself predict such a difference. Although sequence data alone cannot reveal which mechanism produced a given split, they can quantify how the overall magnitude of punctuated change differs between lineages in different terrain.

Douglas *et al*. [7] introduced the Gamma Spike model, a framework for inferring punctuated evolution implemented in BEAST 2 [34]. This model places a stochastic burst of change at every branching event, including those hidden by extinction or incomplete sampling, and estimates these bursts jointly with the tree and a relaxed molecular clock. Spike models are supported across a range of empirical datasets and can make diversification-rate estimates more robust [35]. The Gamma Spike model, however, draws all bursts independently from a single distribution and assumes that birth, death and sampling rates are shared across lineages and constant through time. Consequently, neither burst sizes nor diversification can depend on lineage states or traits.

Here we remove these restrictions. We embed the Gamma Spike model in birth–death processes with piecewise-constant (skyline) rates and with multiple lineage types, allowing diversification rates to vary through time and both diversification and the spike distribution to depend on a lineage’s type. Daughter lineages inherit their parent’s type at branching, and lineages can transition between types along a branch. We also provide a formulation of the spike prior for sampled-ancestor trees that uses variable selection, so that spikes can be combined with the standard proposals that update the tree and with separate clock models for different data partitions. We implement the model in the MultiTypeSpikeModel package for BEAST 2 with custom proposals (detailed in the electronic supplementary material, section S4) and validate it in a simulation study.

We then apply it to Indo-European cognate data [36], with lineage types defined by terrain ruggedness, to test whether rugged terrain is associated with larger punctuational bursts of lexical replacement. Indo-European is well suited to this test because it combines a large, expert-coded cognate dataset including many historical languages with a geographic range spanning lowland plains and high mountains, alongside an extensively documented historical and archaeological record. Because the tree, the types and the lexical data are modelled jointly, we can ask separately whether terrain is associated with three distinct quantities. The *spike mean* is the expected amount of lexical replacement at a split [8]. The *net diversification rate*, the difference between the rates at which lineages split and go extinct, governs how fast the number of languages grows. *Turnover*, the ratio of the extinction rate to the splitting rate, measures how many lineages are lost for each split, regardless of the growth: under high turnover, frequent splits are offset by frequent extinctions. Because present-day language diversity—both the number of languages and how much they differ—reflects net diversification, turnover and burst magnitude together, estimating these three quantities jointly lets us test whether each varies with terrain type.

## 2 Methods

We extend the Gamma Spike framework [7] to birth–death–sampling rates that are piecewise constant through time and depend on lineage type, with type-specific spike parameters (figure 2). The notation is summarised in the electronic supplementary material, table S1, and the full model details are provided in section S2.

**Figure 2:**
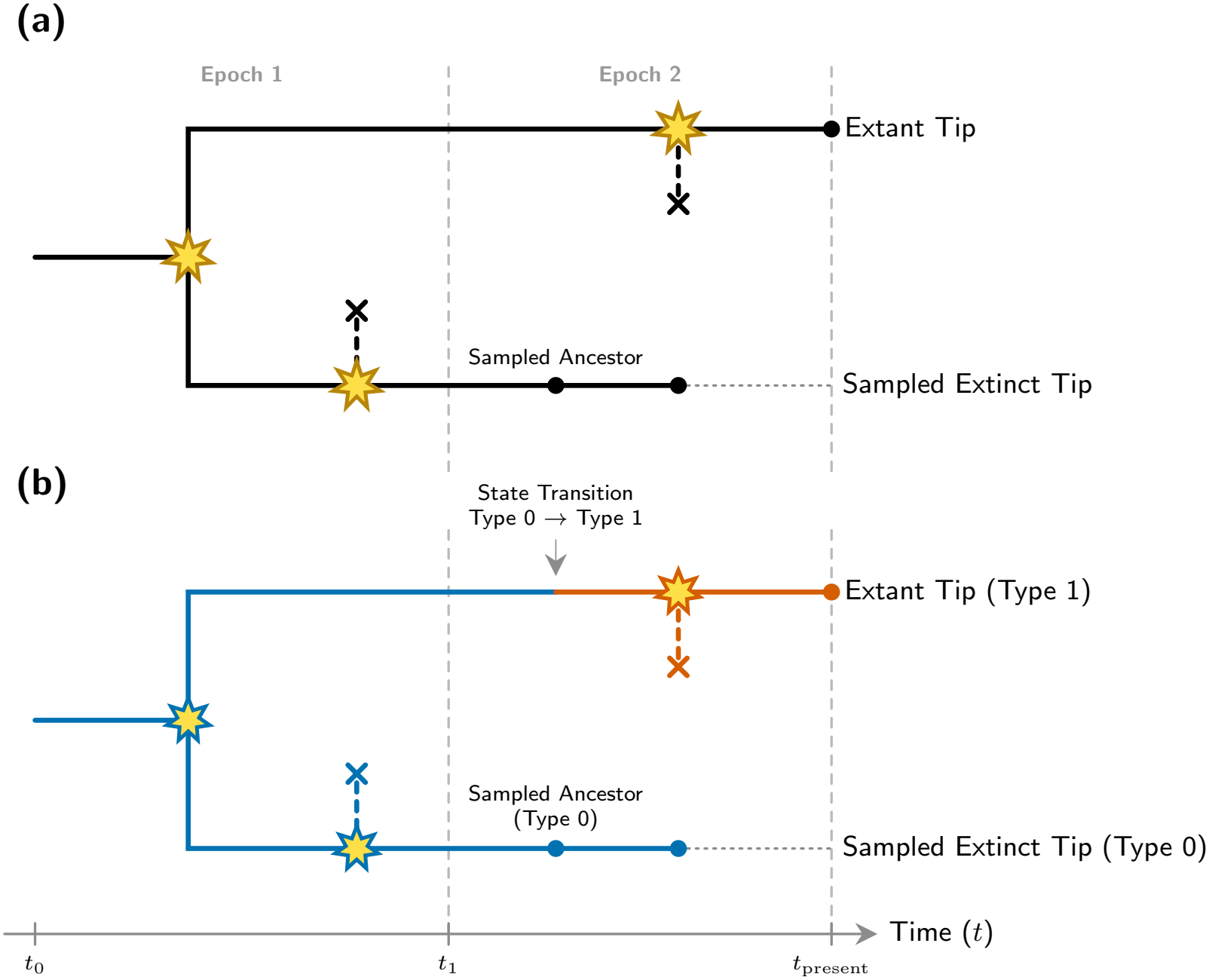
Features supported by the most general model: skyline rates, sampled ancestors and multiple types. In both panels, lineages accumulate gradual change along branches and punctuated bursts at branching events. Stars mark bursts at branching events; dashed branches ending in crosses represent unsampled descendant lineages. A sampled ancestor is a sampling event rather than a split, so it carries no spike. Rates are constant within each epoch but can differ between epochs. (a) With a single type, all lineages share one spike mean and one set of rates in each epoch. (b) With multiple types, lineages can transition between discrete types (e.g. Type 0 and Type 1), each with its own spike mean (e.g.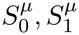) and rates; sampled ancestors, like tips, have observed types.

### 2.1 The birth–death–sampling model

We model the time-tree as the outcome of a birth–death–sampling process [37], in which each lineage branches at rate *λ*, dies at rate *µ* and is sampled through time at rate *ψ*, while lineages surviving to the present are sampled with probability *ρ*. A sampled lineage is removed from the process with probability *ξ*; when *ξ <* 1, it can continue to evolve and appear in the tree as a direct ancestor of later samples (a *sampled ancestor*). Setting *ξ* = 0 gives the fossilised birth–death process, in which sampling a historical language or fossil does not end its lineage [38, 39]. Because the reconstructed tree contains only lineages with sampled descendants, branching events at which one daughter lineage went extinct or remained unsampled are unobserved; we term these *hidden* branching events.

### 2.2 The Gamma Spike model

The birth–death–sampling process generates a rooted, binary time-tree *T* in which branch *e* has duration *τ*^*e*^. Sequences or characters *D* evolve on the tree by gradual change along the branches and punctuated bursts at branching events, and the evolutionary distance *d*^*e*^ is the total change accumulated along branch *e*. We decompose *d*^*e*^ into these two components and infer the tree, the distances and the parameters of both components jointly from *D* by Bayesian inference.

We summarise the Gamma Spike model of Douglas *et al*. [7] in our notation. Under a relaxed clock [40, 41], change accumulates along branch *e* at rate *r*^*e*^*ω*, where *ω* is the clock rate and *r*^*e*^ a relative rate of the branch. The Gamma Spike model adds an instantaneous burst of change at each branching event, hidden or observed, and the bursts on branch *e* sum to its *spike s*^*e*^:

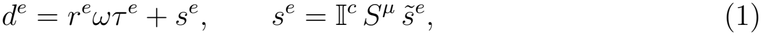

where the *spike mean S*^*µ*^ is the mean size of a burst, the *latent spike* 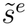 is the sum of the bursts on branch *e* in units of *S*^*µ*^, and the *clock-model indicator* I^*c*^ switches the spike component on (1) or off (0), in which case the model reduces to a relaxed clock. A sampled ancestor is a sampling event rather than a split, so it adds no burst.

In units of *S*^*µ*^, each burst is drawn independently from 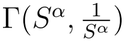 (shape–scale parameterisation, as for all Gamma distributions here), so that the *spike shape S*^*α*^ controls the variation among bursts. With *N*^*e*^ branching events on branch *e*, additivity of the Gamma distribution gives the latent spike distribution as

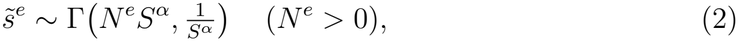

and 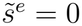 when *N*^*e*^ = 0. A branch that starts at a split has *N*^*e*^ = 1 + *B*^*e*^, where *B*^*e*^ is the number of hidden branching events along it, whereas the continuing branch below a sampled ancestor has *N*^*e*^ = *B*^*e*^. Hidden branching events form a Poisson process with rate 2*λp*(*t*), where *p*(*t*) is the probability that a lineage present at time *t* leaves no sampled descendants [42, 43], so that on a branch from time 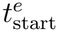 to 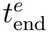

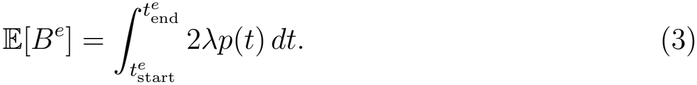

### 2.3 Piecewise-constant birth–death–sampling rates

Our first extension lets the birth, death and sampling rates take different values in *K* epochs with boundaries *t*_0_ *< t*_1_ *< · · · < t*_*K*_ [44] (figure 2a), so that *λ*(*t*) = *λ*_*k*_, *µ*(*t*) = *µ*_*k*_ and *ψ*(*t*) = *ψ*_*k*_ for *t* ∈ [*t*_*k*−1_, *t*_*k*_). Equation (3) then holds with *p*(*t*) computed from these rates as in Stadler *et al*. [44], and the integral is a sum of closed-form terms, one for each epoch that the branch spans.

### 2.4 The multi-type spike model

We next extend the spike model to a multi-type birth–death process with *M* types (figure 2b), in which a lineage of type *i* branches at rate *λ*_*i*_(*t*), dies at rate *µ*_*i*_(*t*), is sampled at rate *ψ*_*i*_(*t*) and transitions to type *j* at rate *m*_*ij*_(*t*), all of which can be piecewise constant. The extant sampling probability *ρ*_*i*_ and removal probability *ξ*_*i*_ can also differ among types. Both daughter lineages inherit the parent’s type at branching. Cladogenetic type changes, in which a daughter lineage enters a different type at branching, are not supported by the spike model. Each type *i* can have its own spike mean 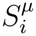, spike shape 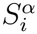 and clock-model indicator 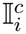, and contributes a spike

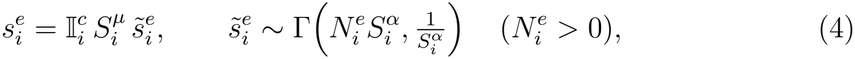

where 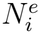 is the number of branching events of type *i* on branch *e*.

The type of a lineage along a branch is not observed. Its probability 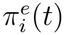, conditional on the tree, the observed tip types and the birth–death–sampling parameters, is obtained by numerically solving the master equation of Vaughan and Stadler [45] along each branch (electronic supplementary material, section S2.2). The observed branching event at the start of a branch is therefore of type *i* with probability 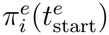, and hidden branching events of type *i* occur at expected rate 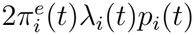, where *p*_*i*_(*t*) is the probability that a type-*i* lineage present at time *t* leaves no sampled descendants. This yields the expected number of hidden branching events

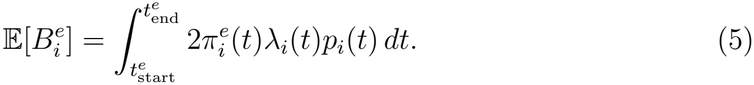

Because these equations must be solved along every branch, and the cost grows quadratically with the number of types, the tree traversal is parallelised following Scire *et al*. [46].

We integrate hidden branching events out of the model, so that they are not part of the Markov chain Monte Carlo (MCMC) state, allowing us to use the multi-type birth–death tree prior of BDMM-Prime [45, 47] without specialised proposals. Along each branch *e*, the number of hidden branching events of type *i* is modelled as Poisson with mean 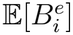. Because the type of the observed event is uncertain, the joint prior over the latent spikes on a branch forms a mixture of Gamma densities across possible types and event counts (electronic supplementary material, section S2.3). This marginalisation is exact in the single-type model, where hidden events follow a Poisson process [42]. In the multi-type model, it is an approximation because uncertainty in the type history induces dependence and overdispersion across types relative to independent Poisson variables; we evaluate this approximation against exact simulated event histories in section 2.6.

### 2.5 Bayesian inference

The joint posterior combines the sequence likelihood, the multi-type birth–death tree prior, the spike prior and priors on the branch rates and remaining parameters (electronic supplementary material, section S2.4). The likelihood depends on the spikes only through the branch distances

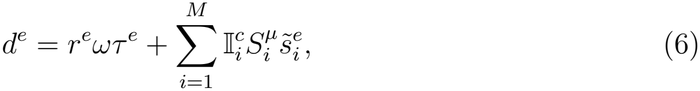

and the branch rates follow *r*^*e*^ ∼ LogNormal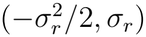, which we also implement in non-centred form; this can improve MCMC mixing when the data carry little information about individual branch rates [48]. As in the Gamma Spike model, the indicators 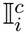 can be estimated by Bayesian stochastic search variable selection (BSSVS) [49], in which the MCMC sampler switches each indicator between 0 and 1. The proportion of samples with 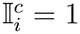 is then the posterior probability that type-*i* branching events carry spikes, marginalised over the other indicators.

#### Sampled ancestors

In BEAST 2, a sampled ancestor is represented as a tip joined to its continuing lineage by a branch of length zero [39]. In the original Gamma Spike model implementation [7], the spike on such a branch is a parameter that must be zero, so any proposal that creates or removes a sampled ancestor must update it jointly through reversible-jump proposals [50]. Because those proposals act on a single set of spikes, they do not extend naturally when multiple clock models—each with its own spikes—share a single tree, as in joint analyses of morphological and molecular data under separate clocks. Instead, we retain a latent spike on every branch and multiply the spike term in equation (6) by an indicator *γ*^*e*^, equal to 0 when the branch length *τ*^*e*^ = 0 and 1 otherwise. When *γ*^*e*^ = 0, the latent spike is drawn from a fixed pseudo-prior [51] that leaves the target posterior unchanged (electronic supplementary material, sections S2.5 and S3), allowing standard tree proposals to move branch lengths to or from zero without updating the spikes.

### 2.6 Simulation studies

We validated the implementation in simulation studies (electronic supplementary material, section S5). Spikes sampled by our implementation matched spikes simulated directly from the model, including on forward-simulated two-type trees that test the Poisson approximation. We then assessed calibration by simulating 100 datasets for each of the single-type and multi-type models with parameters drawn from the prior and analysing each under the same model. A valid implementation should place true values inside the 95% highest posterior density (HPD) intervals (the narrowest intervals containing 95% of posterior probability) in approximately 95% of replicates. This held across every parameter, with coverage ranging from 90% to 98% of replicates, inside the 90–99% range expected from binomial sampling error alone. Because an uninformative posterior matching the prior would also achieve nominal coverage, we also measured how strongly the data informed each parameter. Spike means were well informed, with 95% HPD intervals only 18–29% as wide as the central 95% prior interval, whereas spike shapes were estimated with less precision (electronic supplementary material, figure S3).

### 2.7 Indo-European case study

#### Data and divergence-time calibrations

We used the IE-CoR cognate-coded basic vocabulary of 161 Indo-European languages, 52 of them historical, with the fossilised birth–death tree prior (section 2.1) and tip-date calibrations of Heggarty *et al*. [36]. The origin of Indo-European remains contested: the root age estimated by Heggarty *et al*. [36] is roughly two millennia earlier than the genetically estimated date for the final unity of Indo-Anatolian (Proto-Indo-European) [52]. Because the oldest attested languages postdate even the youngest proposed age for the Indo-European origin by roughly two millennia, there is limited information in the data alone to infer the deepest divergences. In the main analysis we therefore used genetic population-history dates as node-age calibrations (electronic supplementary material, table S7): the root at 4400–4000 BCE and the first non-Anatolian split at 3700–3300 BCE, which constrains Anatolian to branch first. Because these calibrations rest on the assumption that the genetic events approximate the corresponding linguistic divergences, sensitivity analysis (iii) instead followed Heggarty *et al*. [36], without node calibrations or topology constraints.

#### Terrain classification

Each language was assigned its reference coordinates from IE-CoR [36], indicating where the sampled variety is or was spoken. Two exceptions whose IE-CoR points fall outside the attested locations were relocated (electronic supplementary material, section S6.2): Brazilian Portuguese (placed in the Atlantic off Portugal for map display) was moved to São Paulo, and Tocharian A (placed in the mountains between the two areas where its texts were found) was moved to Karashahr. For each language we computed the 90th percentile of the Vector Ruggedness Measure (VRM) [53], from the EarthEnv topography layers at 1 km resolution [54], within a 25 km buffer of this point, and divided languages into Low and High ruggedness by optimal one-dimensional *k*-means clustering [`Ckmeans.1d.dp;` 55] with *k* = 2 (figure 3; 140 Low and 21 High).

**Figure 3:**
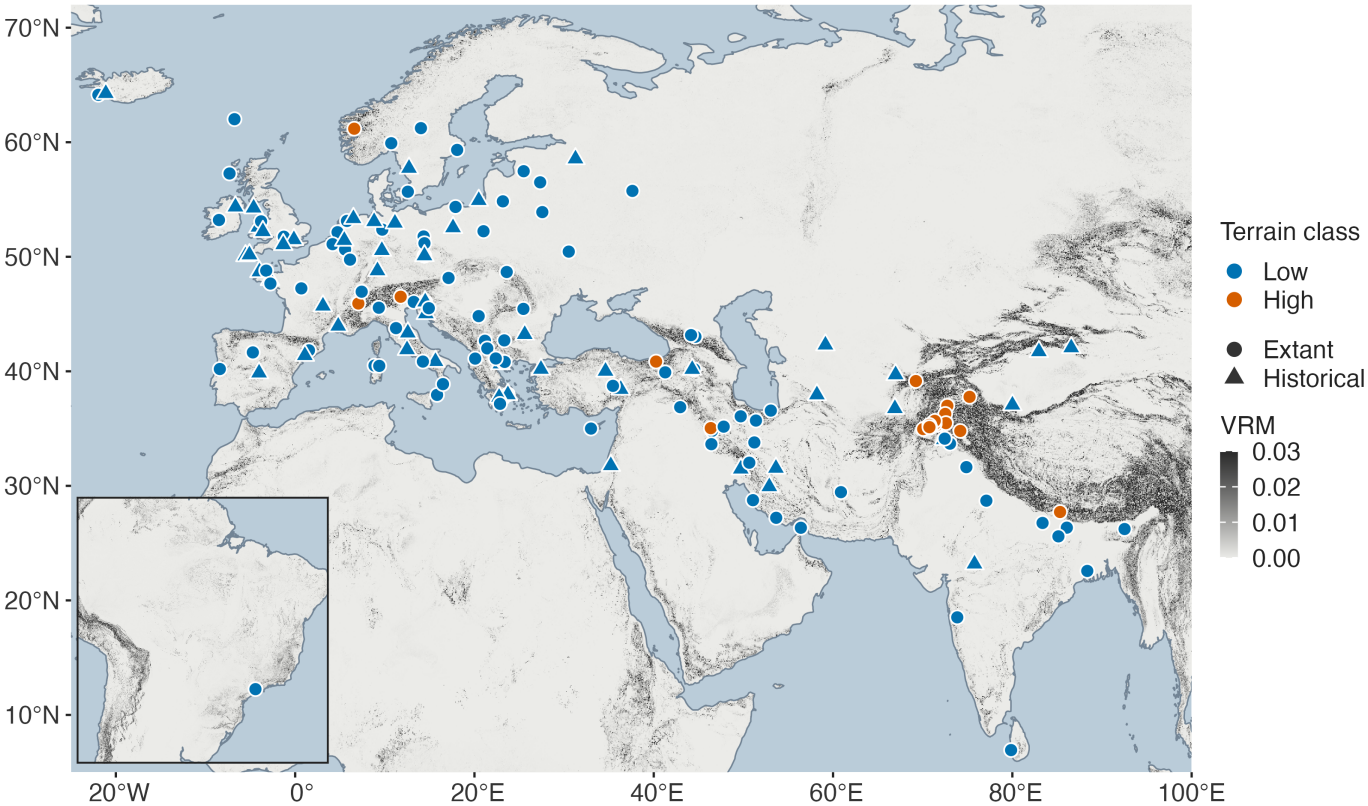
Terrain ruggedness across the range of the sampled Indo-European languages. Grey shading shows the Vector Ruggedness Measure (VRM) at 1 km resolution; points show languages, coloured by the terrain class used in the main analysis (90th percentile of VRM within 25 km, two classes) and shaped by whether the language is extant or historical. Inset: Brazilian Portuguese.

#### Model specification

Terrain class defined lineage type in a two-type fossilised birth–death model (section 2.4), with Low- and High-ruggedness types. Tip types were fixed to known values and the types of internal nodes were integrated over. The process was started in the Low class. This choice does not favour a particular homeland: languages located in or near the main proposed homelands—the Pontic–Caspian steppe [52, 56], Anatolia [57] and the region south of the Caucasus [36]—all fall in the Low class. As in Gavryushkina *et al*. [39], the birth, death and sampling rates were parameterised by the net diversification rate *λ* − *µ*, the turnover *µ/λ* and the sampling proportion *ψ/*(*ψ* + *µ*). Net diversification rate, turnover, migration rates, spike mean and spike shape took type-specific values; the sampling proportion of historical languages, the extant sampling probability *ρ* and the relaxed clock for gradual change were shared by both types. The clock-model indicators of all terrain types were fixed to 1, and to 0 in sensitivity analysis (iv). The two spike means received independent, identical priors. The priors on the branching-process, clock and spike parameters are listed in the electronic supplementary material, table S6; the binary covarion substitution model and the data partitions follow Heggarty *et al*. [36], with partition-specific mutation rates weighted by the number of meanings per partition, as in King [58].

#### Sensitivity analyses and controls

We repeated the analysis (i) with a 50 km buffer; (ii) with three terrain classes (Low, Medium, High), with the process started in the Low or Medium class with equal probability and with net diversification rate and turnover shared by the Low and Medium classes; (iii) without the two internal node calibrations and their monophyly constraints, and with the process started in either class with equal probability; (iv) with the spike component switched off (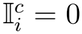 for both types), leaving a relaxed clock, to test whether the differences in the branching process depend on the spike component; and (v) with a shrinkage prior that pulls the ratio of spike means towards one, log 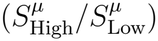∼ *N* (0, 0.5^2^), which places 95% prior probability on ratios between 0.38 and 2.7.

As controls, we (vi) generated one random permutation of terrain labels across languages, to test whether the model attributes terrain-independent heterogeneity to an arbitrary partition [59]; (vii) repeated the permutation analysis under the shrinkage prior used in (v); and (viii) ran the model without the lexical data, so that only the priors and the tip types and ages inform the parameters.

#### MCMC

For each analysis, we pooled 9 to 12 independent chains after burn-in. Every assessed parameter had a combined effective sample size (ESS) above 200 and a potential scale reduction factor 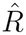 [60] below 1.05, except one substitution-model parameter in the analysis without lexical data, which converged in all other analyses and does not enter any of the reported comparisons (electronic supplementary material, section S6.5).

#### Comparisons between terrain classes

We compared each parameter between the High and Low types: for spike means, by the ratio of the two values (High divided by Low), and for turnover and net diversification rate, by their difference (High minus Low). Because both classes shared the relaxed clock and had identical spike-mean priors, the priors do not favour a ratio above or below one, and the ratio measures how much larger bursts are in one class than in the other. Each ratio or difference was summarised by its posterior median and 95% HPD interval, and by the posterior probability that the High-type value exceeds the Low-type value, *P* (High *>* Low). We call a ratio or difference clearly supported when its 95% HPD interval excludes one (for ratios) or zero (for differences). Estimates are reported as posterior median [lower, upper bound of the 95% HPD interval] throughout.

## 3 Results

### 3.1 Terrain associations

In the main analysis, the spike mean in High-ruggedness lineages was approximately eleven times that in Low-ruggedness lineages (High/Low ratio 10.7 [6.49, 16.4]; *P* (High *>* Low) *>* 0.999; figure 4a, main analysis). The posterior medians were 1.5 *×* 10^−3^ [9.2 *×* 10^−4^, 2.1 *×* 10^−3^] for 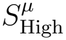 and 1.4 *×* 10^−4^ [7.7 *×* 10^−5^, 2.0 *×* 10^−4^] for 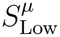 (electronic supplementary material, figure S8). Turnover, the ratio of extinction to splitting rate, was lower in High-ruggedness lineages (posterior medians 0.324 versus 0.880; difference −0.551 [−0.843, −0.243]; *P* (High *>* Low) *<* 0.001; figure 4b), indicating that fewer lineages were lost per split. The posterior median net diversification rate, the rate at which the number of lineages grows, was higher in High-ruggedness lineages (1.08 versus 0.583 per thousand years), but the difference was not clearly supported (0.498 [−0.127, 1.12]; *P* (High *>* Low) = 0.941; figure 4c).

**Figure 4:**
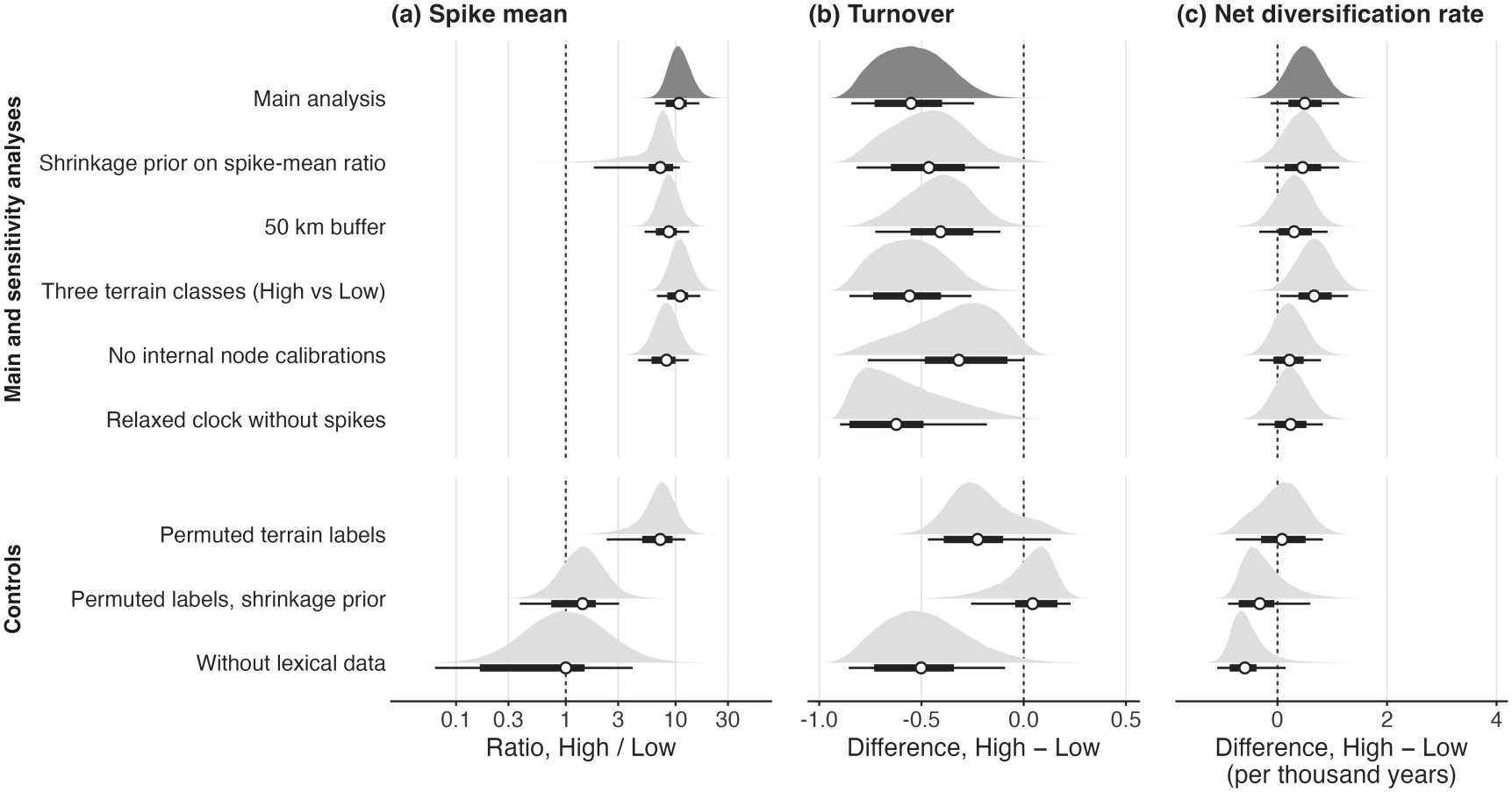
High-versus-Low comparisons across the main analysis, sensitivity analyses and controls: (a) ratio of spike means, (b) difference in turnover and (c) difference in net diversification rate (High minus Low; net diversification differences are per thousand years). Densities show the posterior of each ratio or difference; the point marks the median and the thick and thin bars the 66% and 95% HPD intervals. The main analysis is shaded darker; dashed lines mark no difference. The model without spikes has no spike mean. For the three-class analysis the comparison is between the High and Low classes.

### 3.2 Sensitivity analyses and controls

Figure 4 shows the High-to-Low ratio of spike means and the High-minus-Low differences in turnover and net diversification rate for every analysis. The upper group contains the main analysis and the sensitivity analyses, which fit the data with the observed terrain classes; the lower group contains the controls, which test whether the results could arise without a real association between terrain and lexical change. The difference in spike means was recovered in every analysis of the upper group that used independent spike-mean priors (figure 4a). The median ratio ranged from 8.26 without the internal node calibrations to 11.0 for the High and Low classes of the three-class analysis, and *P* (High *>* Low) exceeded 0.999 in each. With three classes, posterior median spike means increased with ruggedness: the High/Medium ratio was 6.79 [3.64, 10.9], whereas the Medium/Low ratio was smaller (1.63 [0.932, 2.53]; electronic supplementary material, figure S9). Lower turnover in High-ruggedness lineages was likewise recovered in the main analysis and every sensitivity analysis (*P* (High *>* Low) ≤ 0.021), including the relaxed clock without spikes (*P* = 0.003). The 95% HPD interval of the difference excluded zero in every case except the analysis without the internal node calibrations. Lower turnover is therefore a property of the branching process that does not depend on the spike component (figure 4b), although the analysis without lexical data shows that it is informed mainly by the priors rather than by the lexical data. With observed terrain labels, the posterior median difference in net diversification was positive in every analysis (*P* (High *>* Low) between 0.781 and 0.981), but it was clearly supported only in the three-class analysis, where the lower bound of the 95% HPD interval lay just above zero (0.669 [0.0412, 1.29]); in all other analyses the interval included zero (figure 4c).

Without lexical data, the median spike-mean ratio was 1.00 [0.0644, 4.07], indicating that the model did not favour either class in this analysis. Net diversification instead tended to be lower in High-ruggedness lineages (difference −0.596 [−1.10, 0.147]; *P* (High *>* Low) = 0.067), and adding lexical data shifted the estimate in a positive direction (0.498). Turnover, in contrast, was already lower in High-ruggedness lineages without lexical data (difference −0.502 [−0.856, −0.0912]; *P* (High *>* Low) = 0.015), close to the estimate with lexical data (−0.551).

With permuted terrain labels, turnover and net diversification showed no clear differences (*P* (High *>* Low) = 0.123 and 0.575), but the spike-mean ratio was also above one under independent priors (7.25 [2.36, 12.3]). Thus, an arbitrary partition of the tips could also capture heterogeneity in punctuated change. The shrinkage prior penalises differences between spike means and provides a more conservative check of the observed difference. Under this prior the ratio for permuted labels fell to 1.42 [0.380, 3.06] (*P* (High *>* Low) = 0.782), whereas the ratio for the observed classes remained clearly supported (7.26 [1.80, 10.9]; *P* (High *>* Low) = 0.994), with its posterior median well outside the central 95% of the prior.

## 4 Discussion

### 4.1 Terrain and punctuated lexical change

The main analysis inferred a mean burst size in rugged terrain approximately eleven times that in less rugged terrain, and larger bursts were supported in every sensitivity analysis. Turnover was lower in rugged terrain, but this difference and the difference in net diversification were sensitive to the priors. Within Indo-European, the evidence linking ruggedness to burst magnitude is therefore clearer than the evidence linking it to rates of branching and extinction.

The spike model cannot identify which mechanism produced the burst at a given split. Even so, larger bursts in rugged terrain are what reduced contact and small founding populations predict (figure 1b,c), the combination that makes up peripatric speciation, whereas selection for divergence while in contact (figure 1a) does not by itself predict them, although our results do not rule it out. Rugged terrain can impede movement and reduce contact between speech communities, the linguistic counterpart of gene flow, so innovations in a newly separated community are less likely to be offset by exchange with its neighbours [20, 30, 31]. In complex topography, this fragmentation can also promote the breakup of dialect chains into distinct subgroups [61]. In biology too, topographically complex regions can promote diversification [62], and linguistic and biological diversity tend to co-occur [63].

Small founding populations and reduced community size may reinforce this divergence (figure 1c). Descendant communities can inherit different primary terms from ancestral synonym sets [64], and we hypothesise that the settlement of isolated valleys by small groups would favour such sorting. Smaller communities and social networks also promote faster diffusion of innovations [24, 65]. A founder effect of this kind requires that the founding group is not absorbed by resident populations. Although most prehistoric language spreads reached inhabited areas where contact effects would have been substantial, some Indo-European spreads may have entered regions thinned by the late Neolithic population decline across Europe [66], a pattern consistent with large-scale steppe-related population turnovers [67].

Active differentiation to mark social boundaries (schismogenesis; figure 1a) [17] may nevertheless contribute: small insular communities can alter their lexicon to signal distinctiveness [19], linguistic features that signal social identity may drive diversification [68], and contact itself can drive divergence as well as convergence [69, 70]. In a global sample, for example, genetic admixture between speaker populations reduced rather than increased the sharing of some linguistic features [71]. More broadly, the mechanisms considered here for the lexicon may also shape grammar: after adjustment for geography, phylogeny and environment, structural linguistic diversity is higher where isolation has kept genetic diversity low [33], although punctuated structural change has not yet been modelled.

### 4.2 Case study limitations

Ruggedness is only one way to operationalise barriers between speech communities, and it is not known which barriers matter most. Others include ecological risk, which determines how much communities depend on exchange with their neighbours for survival and offers one explanation for the association between climate and language density [28, 72], and pathogen load, which can limit dispersal and contact between groups even where terrain is not rugged [73, 74]. Because lineage types can be defined by any discrete covariate, the model can test such alternatives in the same way, and effect sizes could then be compared across covariates and language families.

Of the quantities we interpret, the spike means are the best constrained. In the calibration study their posteriors were much narrower than the prior (electronic supplementary material, figure S3a–c), and in the empirical analyses the lexical data clearly inform the ratio of spike means between classes. On the other hand, the absolute division of lexical change into gradual and punctuated components is less well identified, because the lexical data constrain the total distance along each branch more tightly than its split between the relaxed clock and the spikes. The proportion of change attributed to spikes therefore depends on the priors on the spike means and the clock rate (electronic supplementary material, table S11), which is why we interpret the ratio of spike means between classes and not the absolute share of punctuated change; the same caution applies to other applications of spike models. Because the relaxed clock was shared by both classes, a systematic difference in gradual rates between them could only be accommodated by the independent branch rates or by the spikes; type-specific clock rates [75] would test whether part of the spike difference reflects faster gradual change in rugged terrain.

The permutation control shows that, with independent, weakly informative priors on the spike means, the multi-type spike model can attribute heterogeneity in punctuated change to an arbitrary partition of the tree. This parallels the tendency of state-dependent diversification models to associate rate heterogeneity with an unrelated trait [59]. Under the shrinkage prior the spike-mean ratio was clearly above one for the observed partition, whereas its 95% HPD interval included one for the permuted partition, but this comparison rests on a single permutation. Two extensions would strengthen such inferences. First, a null distribution derived from many permutations would calibrate the spike-mean ratio against arbitrary partitions directly. Second, a hidden-state component, as in hidden-state speciation–extinction models [76], could absorb spike heterogeneity unrelated to the observed trait. Such heterogeneity could arise from unmeasured covariates such as climate [29] or from other mechanisms, such as small population size rather than physical isolation (figure 1c rather than b) [77].

The differences in turnover and net diversification rate are less well constrained than the ratio of spike means. They are estimated jointly with the tree and spike parameters from one language family, comprising 161 sampled languages, only 21 of them in rugged terrain. These estimates are also shaped by the priors on the rates, the tip ages and types, the node calibrations and the extant sampling probability, which was fixed and shared between classes. The analysis without lexical data shows that both differences are sensitive to the model’s priors and may not be driven by clear signal in the lexical data, so we treat them as inconclusive.

### 4.3 Extensions and broader applications

Historical languages were treated as point samples, although many are attested over several centuries. The stratigraphic-range extension of the fossilised birth–death model integrates over all occurrences within a range and distinguishes speciation modes, including budding, in which a small population separates from a parent that continues largely unchanged [78, 79]. Combining ranges with spikes would be particularly valuable for two reasons. First, gradual change scales with branch duration whereas spikes do not, so the ages assigned to historical languages bear directly on how change is divided between the two components. Second, each branching event currently places an independent spike on both daughter lineages, as expected when a population splits into two comparable parts. Under budding, most of the punctuated change should instead fall on the budding lineage alone, so such a model would allow tests of asymmetric versus symmetric punctuated change.

More generally, the framework applies beyond language evolution to any system where punctuated change may depend on the state of a lineage. Punctuated patterns have been reported in the fossil record, in tumours and in viruses [15]. In macroevolution, the mechanisms of figure 1 predict that traits governing dispersal, population size and reproductive isolation should also govern how much change accompanies speciation. Coupling such states to spikes would test whether they shape the genetic or phenotypic change at speciation, not only the rate of speciation [11]. In pathogens, punctuational signal has been detected in the early evolution of SARS-CoV-2 [80], and a multi-type spike model could test whether the magnitude of change associated with transmission differs among host types or settings. In single-cell and developmental phylogenetics, trees are built from somatic mutations or lineage-tracing edits [81]. Some mutational processes appear linked to cell division, and their rates differ between tissues [82]. Models with mutations at cell division already exist for somatic evolution [83], and cancers can acquire copy-number changes in short bursts followed by long periods of clonal stasis [84]. A multi-type spike model could test whether cell types or tissue environments differ in the amount of change that accompanies each division, separately from how often cells divide.

Punctuated evolution remains relatively understudied in statistical phylogenetics, where it is often omitted entirely or modelled under restrictive assumptions. By allowing spike distributions to depend on lineage state and diversification rates to vary through time, our framework makes hypotheses about punctuated change directly testable. Applied to Indo-European languages, it links variation in the magnitude of lexical bursts to physical geography. More broadly, state-dependent spike models with time-varying diversification rates provide a foundation for testing hypotheses about the molecular, cellular, ecological or social mechanisms that shape rapid evolutionary change across biological and cultural systems.

## Ethics

This work did not require ethical approval from a human subject or animal welfare committee.

## Data, code and materials availability

The MultiTypeSpikeModel package for BEAST 2 is available on GitHub (https://github.com/EwanCiuffi/MultiTypeSpikeModel) under the GNU General Public License. The analysis code, BEAST 2 configurations, terrain covariates and summary results are available at https://github.com/EwanCiuffi/multi-type-spike-model-material. Supplementary material is available online.

## Author contributions

E.C.: Conceptualisation; Data curation; Formal analysis; Investigation; Methodology; Project administration; Software; Validation; Visualisation; Writing –original draft. B.B.: Conceptualisation; Supervision; Writing –review and editing.

T.G.V.: Conceptualisation; Methodology; Supervision; Validation; Writing –review and editing.

T.S.: Conceptualisation; Funding acquisition; Methodology; Resources; Supervision; Validation; Writing –review and editing.

All authors gave final approval for publication and agreed to be held accountable for the work performed therein.

## Acknowledgements

We thank Haobo Yuan for helpful discussions throughout the project, and Ugnė Stolz for useful feedback on the early stages of the software implementation. We also thank John Mansfield, Paul Widmer, and Thomas Roberts for insightful discussions on schismogenesis in language evolution.

