## Supplementary material for "A Bayesian inference framework for trait-dependent punctuated evolution reveals geographic variation in Indo-European lexical change"




| | | |
|---|---|---|
| **S1** | **Notation** | **3** |
| **S2** | **Model details** | **4** |
| S2.1 | Piecewise-constant rates | 4 |
| S2.2 | The multi-type spike model | 4 |
| S2.3 | Marginalisaing hidden branching events | 5 |
| S2.4 | Posterior distribution | 6 |
| S2.5 | Latent spikes on sampled-ancestor branches | 6 |
| **S3** | **BSSVS and reversible-jump proposals for sampled ancestors** | **7** |
| S3.1 | Notation and assumptions | 7 |
| S3.2 | BSSVS formulation | 8 |
| S3.3 | Reversible-jump formulation | 8 |
| S3.4 | Matching acceptance factors | 8 |
| **S4** | **MCMC proposals** | **9** |
| S4.1 | Spike flip proposal | 9 |
| S4.2 | Spike up-down proposal | 9 |
| S4.3 | Targeted spike proposal | 9 |
| **S5** | **Simulation studies** | **10** |
| S5.1 | Validation of spike-prior sampling | 10 |
| S5.2 | Comparison with exact forward simulations | 11 |
| S5.3 | Calibration studies | 12 |
| **S6** | **Indo-European analysis** | **20** |
| S6.1 | Data and substitution model | 20 |
| S6.2 | Terrain classification | 21 |
| S6.3 | Model configuration | 21 |
| S6.4 | Divergence-time calibrations | 22 |
| S6.5 | MCMC convergence | 23 |
| S6.6 | Posterior distributions in the main analysis | 24 |
| S6.7 | Sensitivity analyses and controls | 24 |

**References** **27**

### S1 Notation

**Table S1:** Notation used in the main text and this supplement. Subscript $i$ or $j$ indexes types in the multi-type model, subscript $k$ indexes epochs of piecewise-constant rates and superscript $e$ indexes branches.

| Symbol | Meaning |
| --- | --- |
| $\mathcal{T} = (G, \tau)$ | Time-tree with topology $G$ and branch durations $\tau = \{\tau^e\}$ |
| $D$ | Sequence or character data |
| $\mathcal{Q}$ | Substitution model parameters |
| $d^e$ | Evolutionary distance along branch $e$ |
| $\omega$, $r^e$, $\sigma_r$ | Clock rate; relative rate of branch $e$; SD of log branch rates |
| $s^e$, $s_i^e$; $\tilde{s}^e$, $\tilde{s}_i^e$ | Spike on branch $e$ (of type $i$); latent spike on branch $e$ (of type $i$) |
| $S^\mu$, $S_i^\mu$; $S^\alpha$, $S_i^\alpha$ | Spike mean (of type $i$); spike shape (of type $i$) |
| $\mathbb{I}^c$, $\mathbb{I}_i^c$ | Clock-model indicator (of type $i$): 1 with spikes, 0 without |
| $\gamma^e$ | Sampled-ancestor indicator: 0 if $\tau^e = 0$, else 1 |
| $N^e$, $N_i^e$ | Number of branching events on branch $e$ (of type $i$) |
| $B^e$, $B_i^e$ | Number of hidden branching events on branch $e$ (of type $i$) |
| $h_i^e$ | Expected number of hidden branching events, $\mathbb{E}[B_i^e]$ |
| $C^e$ | Type of the observed branching event at the start of branch $e$ (for branches starting at a split) |
| $t_{\text{start}}^e$, $t_{\text{end}}^e$ | Start (older) and end (younger) times of branch $e$; time increases towards the present |
| $t_k$ | Epoch boundary; epoch $k$ spans $[t_{k-1}, t_k)$ |
| $\lambda$, $\lambda_i$ | Birth rate: rate at which a lineage (of type $i$) splits |
| $\mu$, $\mu_i$ | Death rate: rate at which a lineage (of type $i$) goes extinct |
| $\psi$, $\psi_i$ | Rate of sampling through time (of type $i$) |
| $\rho$, $\rho_i$ | Probability of sampling a lineage (of type $i$) alive at the present |
| $m_{ij}$ | Migration rate from type $i$ to type $j$ |
| $\xi$, $\xi_i$ | Probability that a sampled lineage (of type $i$) is removed |
| $\theta$ | All birth–death–sampling parameters ($\lambda$, $\mu$, $\psi$, $\rho$, $m_{ij}$, $\xi$) |
| $\lambda_i - \mu_i$ | Net diversification rate (of type $i$): growth rate of lineages |
| $\mu_i/\lambda_i$ | Turnover (of type $i$): extinctions per split |
| $p(t)$, $p_i(t)$ | Probability that a lineage (of type $i$) at $t$ has no sampled descendants |
| $\pi_i^e(t)$ | Probability of type $i$ on branch $e$ at $t$, given $\mathcal{T}$, tip types and $\theta$ |
| $g_i^e(t)$ | Partial density of the subtree below branch $e$, given type $i$ at $t$ |
| $M$ | Number of types |

### S2 Model details

This section specifies the extensions of the Gamma Spike model summarised in the main text: piecewise-constant rates (section S2.1), multiple lineage types (section S2.2), the spike prior with hidden branching events integrated out (section S2.3), the joint posterior (section S2.4) and the treatment of sampled ancestors (section S2.5). The birth–death–sampling tree prior and the Gamma Spike model itself are described in the main text (sections 2.1 and 2.2), and the notation is summarised in table S1. Gamma distributions $\Gamma(a, b)$ have shape $a$ and scale $b$.

#### S2.1 Piecewise-constant rates

In the Gamma Spike model with constant rates, hidden branching events on branch $e$ form a Poisson process with rate $2\lambda p(t)$, where $p(t)$ is the probability that a lineage present at time $t$ leaves no sampled descendants, so that the expected number of hidden events between the start and end times of the branch is

$$\mathbb{E}[B^e] = \int_{t^e_{\text{start}}}^{t^e_{\text{end}}} 2\lambda p(t)\, dt, \tag{S1}$$

which has a closed form.

The first extension allows the birth–death–sampling parameters to vary in a piecewise-constant (skyline) fashion [1], which changes this expectation. The process time is partitioned into $K$ epochs with boundaries $t_0 < t_1 < \cdots < t_K$, so that $\lambda(t) = \lambda_k$, $\mu(t) = \mu_k$ and $\psi(t) = \psi_k$ for $t \in [t_{k-1}, t_k)$. Equation (S1) then holds with $p(t)$ computed from these rates as in Stadler *et al.* [1]. Within each epoch the integrand has the constant-rate form, so the integral is a sum of closed-form terms, one for each epoch that the branch spans.

#### S2.2 The multi-type spike model

The second extension is a multi-type birth–death process with $M$ types, in which a lineage of type $i$ branches at rate $\lambda_i(t)$, dies at rate $\mu_i(t)$, is sampled at rate $\psi_i(t)$ and transitions to type $j$ at rate $m_{ij}(t)$, all of which can be piecewise constant as in section S2.1. The extant sampling probability $\rho_i$ and removal probability $\xi_i$ can also differ among types. Both daughter lineages inherit the parent's type at branching. Cladogenetic type changes, in which a daughter lineage enters a different type at branching, are not supported by the spike model.

Each type $i$ has its own spike mean $S_i^\mu$, spike shape $S_i^\alpha$ and clock-model indicator $\mathbb{I}_i^c$, and contributes a spike

$$s_i^e = \mathbb{I}_i^c\, S_i^\mu\, \tilde{s}_i^e, \qquad \tilde{s}_i^e \sim \Gamma\left(N_i^e S_i^\alpha, \tfrac{1}{S_i^\alpha}\right) \quad (N_i^e > 0), \tag{S2}$$

where $N_i^e$ is the number of branching events of type $i$ on branch $e$.

Let $V^e(t)$ be the type of the lineage on branch $e$ at time $t$, with probability distribution $\pi_i^e(t) = \mathbb{P}(V^e(t) = i)$, conditional on the reconstructed tree, the observed tip types and the birth–death–sampling parameters. The type $C^e$ of the observed branching event at the start of the branch is uncertain, with $\mathbb{P}(C^e = c) = \pi_c^e(t^e_{\text{start}})$. With $B_i^e$ hidden events of type $i$,

$$N_i^e = B_i^e + \mathbf{1}(C^e = i), \tag{S3}$$

except below a sampled ancestor, where there is no observed branching event and $N_i^e = B_i^e$. A type with no branching events on the branch contributes a point mass at zero, $\tilde{s}_i^e = 0$ when $N_i^e = 0$. Marginalising over $C^e$ makes the joint prior of the latent spikes $(\tilde{s}_1^e, \ldots, \tilde{s}_M^e)$ a mixture over the $M$ possible types of the observed event (section S2.3).

The type probabilities are obtained by numerically solving the master equation of Vaughan and Stadler [2],

$$\frac{d}{dt}\pi_i^e(t) = \sum_{j \neq i} \left[ Q_{ji}(t)\pi_j^e(t) - Q_{ij}(t)\pi_i^e(t) \right], \qquad Q_{ij}(t) = m_{ij}(t)\frac{g_j^e(t)}{g_i^e(t)} \quad (i \neq j), \tag{S4}$$

where $g_i^e(t)$ is the partial probability density of the observed subtree below branch $e$, given that the lineage is of type $i$ at time $t$. Conditional on type $i$, hidden branching events occur at rate $2\lambda_i(t)p_i(t)$, where $p_i(t)$ is the probability that a type-$i$ lineage present at time $t$ leaves no sampled descendants. Averaging over lineage type gives the expected rate $2\pi_i^e(t)\lambda_i(t)p_i(t)$, which yields an expected type-$i$ hidden event count of:

$$\mathbb{E}[B_i^e] = \int_{t_{\text{start}}^e}^{t_{\text{end}}^e} 2\pi_i^e(t)\lambda_i(t)p_i(t)\, dt. \tag{S5}$$

Because these equations must be solved along every branch, and the cost grows quadratically with the number of types, the tree traversal is parallelised following Scire *et al.* [3].

#### S2.3 Marginalisaing hidden branching events

Hidden branching events are integrated out of the model, so that they are not part of the MCMC state and the multi-type birth–death tree prior of BDMM-Prime [2, 4] can be used without specialised proposals. For branch $e$ and type $i$, let $h_i^e = \mathbb{E}[B_i^e]$ be the expected number of hidden branching events (equation (S5)); the number of these events is taken to be Poisson distributed with mean $h_i^e$. This is exact in the single-type model. In the multi-type model it is an approximation, because uncertainty in the type history makes the counts of different types dependent and more variable than independent Poisson variables; section S5 assesses its effect against exact simulated event histories.

Given $N_i^e = B_i^e + \mathbf{1}(C^e = i)$ branching events of type $i$, the latent spike is Gamma distributed with shape $N_i^e S_i^\alpha$ and scale $1/S_i^\alpha$, or exactly zero if $N_i^e = 0$. Let $o = 1$ if the observed event at the start of the branch is of type $i$, and $o = 0$ otherwise. Summing over the Poisson number of hidden events, the latent spike of type $i$ is zero with probability $e^{-h_i^e}$ when $o = 0$ and never zero when $o = 1$. When positive, its density is

$$p(\tilde{s}_i^e = x \mid o) = \sum_{b=1-o}^{\infty} \text{Pois}(b; h_i^e)\ \text{Gamma}(x; (b + o)S_i^\alpha, 1/S_i^\alpha), \qquad x > 0, \tag{S6}$$

where the sum starts at $b = 1 - o$ so that $b + o \geq 1$: a positive spike needs at least one branching event.

The type $C^e$ of the observed event is uncertain, so the latent spikes of the different types are dependent. Their joint prior is a mixture over $C^e$,

$$p(\tilde{s}_1^e, \ldots, \tilde{s}_M^e \mid S^\alpha, \mathcal{T}, \theta) = \sum_{c=1}^{M} \pi_c^e(t_{\text{start}}^e)\, p(\tilde{s}_c^e \mid o = 1) \prod_{i \neq c} p(\tilde{s}_i^e \mid o = 0), \tag{S7}$$

where each factor includes the probability of a zero spike. For a continuing branch below a sampled ancestor there is no observed event, so $o = 0$ for every type and the spikes are independent. The implementation evaluates the probability of a zero spike separately from the density of positive spikes.

The summands in equation (S6) are log-concave in $b$, so once they decrease, the ratio $q$ of consecutive terms can only decrease further and the remaining tail is at most the current term times $q/(1-q)$. We sum the series in log space until $b \geq h_i^e$, the terms decrease and this geometric bound falls below $10^{-12}$ of the running sum. Truncating at a fixed Poisson quantile instead would neglect terms that dominate for large spikes on branches with few expected hidden events.

#### S2.4 Posterior distribution

The joint posterior density is

$$
\begin{aligned}
\overbrace{p(\mathcal{T}, \mathcal{Q}, \theta, r, \omega, \sigma_r, \tilde{s}, S^\mu, S^\alpha, \mathbb{I}^c \mid D)}^{\text{posterior}} \propto{} & \overbrace{p(D \mid \mathcal{T}, \mathcal{Q}, r, \omega, \tilde{s}, S^\mu, \mathbb{I}^c)}^{\text{sequence likelihood}} \\
& \times \overbrace{p(\mathcal{T} \mid \theta)}^{\text{tree prior}} \; \overbrace{p(r \mid \sigma_r)}^{\text{branch-rate prior}} \; \overbrace{p(\tilde{s} \mid S^\alpha, \mathcal{T}, \theta)}^{\text{spike prior}} \\
& \times \overbrace{p(\theta)\, p(\mathcal{Q})\, p(\omega)\, p(\sigma_r)\, p(S^\mu)\, p(S^\alpha)\, p(\mathbb{I}^c)}^{\text{priors on the remaining parameters}},
\end{aligned}
\tag{S8}
$$

where $\mathcal{Q}$ denotes the substitution model parameters and $\theta$ the birth–death parameters. In the multi-type model, $\mathcal{T}$ includes the observed tip types, and $\theta$, $\tilde{s}$, $S^\mu$, $S^\alpha$ and $\mathbb{I}^c$ collect the type-specific values. The likelihood depends on the spikes only through the branch distances

$$
d^e = r^e \omega \tau^e + \sum_{i=1}^{M} \mathbb{I}_i^c S_i^\mu \tilde{s}_i^e. \tag{S9}
$$

The branch-rate multipliers have the hierarchical prior $r^e \sim \text{LogNormal}(-\sigma_r^2/2, \sigma_r)$, where $\sigma_r$ is the standard deviation of the log branch rates. In the non-centred parameterisation [5], this is given by:

$$
r^e = \exp\left(\sigma_r z^e - \frac{\sigma_r^2}{2}\right), \qquad z^e \sim \mathcal{N}(0, 1). \tag{S10}
$$

As in the Gamma Spike model, the indicators $\mathbb{I}_i^c$ can be estimated by Bayesian stochastic search variable selection (BSSVS) [6], in which the Markov chain Monte Carlo (MCMC) sampler switches each indicator between 0 and 1. The proportion of samples with $\mathbb{I}_i^c = 1$ is then the posterior probability that type-$i$ branching events carry spikes, marginalised over the other indicators.

#### S2.5 Latent spikes on sampled-ancestor branches

In BEAST 2, a sampled ancestor is represented as a tip joined to its continuing lineage by a branch of length zero [7]. A sampled ancestor is a sampling event rather than a split, so this branch carries no spike. In the original implementation [8], the spike on a branch is a parameter that must be zero when the branch has zero length, so any change to the tree that creates or removes a sampled ancestor must update that spike jointly, using dedicated reversible-jump proposals [9]. Because these proposals act on a single set of spikes, they cannot be used when several clock models, each with its own spikes, share one tree, as when morphological and molecular data are analysed under separate clocks.

We instead keep a latent spike on every branch and let the sampled-ancestor indicator

$$\gamma^e = \begin{cases} 0 & \tau^e = 0, \\ 1 & \tau^e > 0 \end{cases} \tag{S11}$$

multiply the spike term of equation (S9), switching its effect on and off, again a BSSVS formulation. When $\gamma^e = 0$ the latent spike does not affect the likelihood, and it is given a fixed proper density, a pseudo-prior [10], in place of the spike prior:

$$\tilde{s}^e \sim \begin{cases} \Gamma(N^e S^\alpha, \frac{1}{S^\alpha}) & \gamma^e = 1, N^e > 0, \\ \delta_0 & \gamma^e = 1, N^e = 0, \\ \Gamma(2, \frac{1}{2}) & \gamma^e = 0, \end{cases} \tag{S12}$$

where the $\gamma^e = 1$ case is the spike prior of the Gamma Spike model (main text, equation (2)), and analogously for each type-specific latent spike $\tilde{s}^e_i$ in the multi-type model, each of which receives its own $\Gamma(2, \frac{1}{2})$ pseudo-prior when $\gamma^e = 0$.

The lineage between the origin of the process and the root (the *root lineage*) is not a branch of the tree and carries no spike; its latent spike likewise follows the pseudo-prior. Since the pseudo-prior integrates to one, it leaves the marginal posterior unchanged and affects only MCMC efficiency; when it matches the reversible-jump proposal density, both formulations give the same acceptance ratio (section S3). Standard tree proposals can therefore change branch lengths to and from zero without updating the spikes.

### S3 BSSVS and reversible-jump proposals for sampled ancestors

We compare the acceptance factors in Bayesian stochastic search variable selection (BSSVS) and reversible-jump (RJ-MCMC) formulations of proposals that create or remove sampled ancestors. For a given proposed spike value, these factors agree when the RJ proposal density equals the pseudo-prior used when $\gamma^e = 0$. The indicator is determined by the tree through equation (S11); it is not an independently updated parameter. The derivation below suppresses the tree-change terms common to both formulations and conditions on the spike component being active.

#### S3.1 Notation and assumptions

Fix a branch $e$, let $D$ denote the data and let $\Theta$ denote all model parameters other than $(\tilde{s}^e, \gamma^e)$, including the substitution model $\mathcal{Q}$, the clock parameters and the spikes on all other branches. Let $P(D, \Theta, s^e)$ collect the likelihood and remaining target factors, excluding the focal spike prior and suppressing tree dependence. Let $p(\tilde{s}^e \mid \gamma^e = 1)$ be the spike prior density on an active branch (the $\gamma^e = 1$ case of equation (S12)) and $f(\tilde{s}^e)$ the pseudo-prior density used when $\gamma^e = 0$ (the other case). Both are probability densities on $(0, \infty)$. We compare two ways of moving between the state $\gamma^e = 0$ (a sampled-ancestor branch, $s^e = 0$) and the state $\gamma^e = 1$ with $\tilde{s}^e = a > 0$ ($s^e = S^\mu a$).

#### S3.2 BSSVS formulation

Under BSSVS the latent variable $\tilde{s}^e$ is always present. Only $\gamma^e$ is proposed to change, with $\tilde{s}^e = a$ held fixed. The joint density is

$$\pi(\Theta, \tilde{s}^e, \gamma^e \mid D) \;\propto\; P(D, \Theta, s^e = S^\mu \tilde{s}^e \gamma^e) \times \begin{cases} p(\tilde{s}^e \mid \gamma^e = 1), & \gamma^e = 1, \\ f(\tilde{s}^e), & \gamma^e = 0, \end{cases}$$

so that

$$\begin{aligned} \pi(\Theta, a, 1 \mid D) \;&\propto\; P(D, \Theta, s^e = S^\mu a)\, p(a \mid \gamma^e = 1), \\ \pi(\Theta, a, 0 \mid D) \;&\propto\; P(D, \Theta, s^e = 0)\, f(a), \end{aligned}$$

since the likelihood does not depend on $\tilde{s}^e$ when $\gamma^e = 0$. The Metropolis–Hastings acceptance probability for $\gamma^e : 0 \to 1$ is

$$\alpha_{\text{BSSVS}}(1 \mid 0) = \min\left\{1,\; \frac{P(D, \Theta, s^e = S^\mu a)}{P(D, \Theta, s^e = 0)} \times \frac{p(a \mid \gamma^e = 1)}{f(a)} \times \frac{q(\gamma^e = 0 \mid \gamma^e = 1)}{q(\gamma^e = 1 \mid \gamma^e = 0)}\right\}. \tag{S13}$$

#### S3.3 Reversible-jump formulation

Under RJ-MCMC [9], $\tilde{s}^e$ exists only when $\gamma^e = 1$. A move from $\gamma^e = 0$ to $\gamma^e = 1$ creates $\tilde{s}^e$ by drawing $a$ from a proposal density $g(a)$. The map between $(\Theta, \gamma^e = 0)$ augmented by $a$ and $(\Theta, \tilde{s}^e = a, \gamma^e = 1)$ is the identity in $a$, so its Jacobian is 1. The two posterior densities are

$$\begin{aligned} \pi(\Theta, a, 1 \mid D) \;&\propto\; P(D, \Theta, s^e = S^\mu a)\, p(a \mid \gamma^e = 1), \\ \pi(\Theta, 0 \mid D) \;&\propto\; P(D, \Theta, s^e = 0), \end{aligned}$$

and the proposal ratio is $q(\gamma^e = 0 \mid \gamma^e = 1)/[q(\gamma^e = 1 \mid \gamma^e = 0)\, g(a)]$, because the reverse move discards $\tilde{s}^e$ deterministically. The acceptance probability is therefore

$$\alpha_{\text{RJ}}(1 \mid 0) = \min\left\{1,\; \frac{P(D, \Theta, s^e = S^\mu a)}{P(D, \Theta, s^e = 0)} \times \frac{p(a \mid \gamma^e = 1)}{g(a)} \times \frac{q(\gamma^e = 0 \mid \gamma^e = 1)}{q(\gamma^e = 1 \mid \gamma^e = 0)}\right\}. \tag{S14}$$

#### S3.4 Matching acceptance factors

Equations (S13) and (S14) give the same acceptance factor for a fixed value $a$ when $g(a) = f(a)$. Any proper density $f$ with suitable support can serve as the pseudo-prior because it integrates out of the marginal posterior over $(\Theta, \gamma^e)$. The analyses use $f = \Gamma(2, \frac{1}{2})$ (equation (S12)). Matching the proposal and pseudo-prior equates the denominators of the two acceptance ratios; it does not cancel the factor $p(a \mid \gamma^e = 1)/f(a)$. Equality of these factors does not imply identical transition kernels, because BSSVS retains a latent spike whereas RJ-MCMC draws a new one. The choice of $f$ leaves the marginal stationary distribution unchanged but can affect mixing, through how well $f(a)$ approximates the conditional distribution of the spike when $\gamma^e = 1$. The latent spike can consequently be retained as an always-present variable updated by ordinary fixed-dimension proposals, keeping the model compatible with partition-specific clock models.

### S4 MCMC proposals

Efficient sampling of latent spikes requires proposals that respect their mixed discrete–continuous structure. We extend two proposals of the Gamma Spike model [8] and add an independence sampler.

#### S4.1 Spike flip proposal

The spike flip proposal (`SpikeFlipOperator`) adds or removes individual latent spikes $\tilde{s}_i^e$. By default, one latent spike is chosen uniformly at random among all branches and, in the multi-type case, all types. If it is zero, a new value is drawn from $\Gamma(S_i^\alpha, \frac{1}{S_i^\alpha})$ (a birth move); otherwise it is set to zero (a death move). The selection probability is the same for a move and its reverse and cancels, so the Hastings ratio contains only the density of the proposed or removed value.

In the multi-type case, the proposal can instead act on the spikes of every type on a single branch simultaneously (option `flipAcrossTypes`). Moves on branches in a mixed state, with some spikes zero and others non-zero, are rejected so that every move has a valid reverse. When all spikes on the branch are zero, new values are drawn independently from their type-specific Gamma distributions and the log Hastings ratio $\log H$ is

$$\log H = -\sum_{i=1}^{M} \log p(\tilde{s}_i^{\text{new}} \mid S_i^\alpha);$$

when all are non-zero and are set to zero, it is

$$\log H = \sum_{i=1}^{M} \log p(\tilde{s}_i^{\text{old}} \mid S_i^\alpha).$$

#### S4.2 Spike up-down proposal

The continuous branch rate $r^e$ and the latent spike $\tilde{s}^e$ are negatively correlated in the posterior, because a larger spike allows the same branch distance $d^e = r^e \omega \tau^e + S^\mu \tilde{s}^e$ with a smaller rate. The spike up-down proposal (`SpikeUpDownOperator`) scales the rate and spikes of one randomly selected branch jointly. A scale factor $c > 0$ is drawn from a Bactrian kernel [11]; in the forward direction $r^e \leftarrow c\, r^e$ and every non-zero $\tilde{s}_i^e \leftarrow \tilde{s}_i^e / c$, and in the reverse direction the opposite. Zero spikes are left unchanged and do not enter the Jacobian. With $n_{\neq 0}$ non-zero spikes on the branch, the log Jacobian is $(1 - n_{\neq 0}) \log c$ in the forward direction and $(n_{\neq 0} - 1) \log c$ in the reverse direction.

#### S4.3 Targeted spike proposal

The targeted spike proposal (`TargetedSpikeOperator`) is an independence sampler that draws a complete new set of spikes for a randomly selected branch from their prior. If the branch starts at an observed branching event, the type of that event is drawn from its type probabilities $\pi_c^e(t_{\text{start}}^e)$. The number of hidden events of each type is drawn as $k_i \sim \text{Poisson}(\mathbb{E}[B_i^e])$, and with $N_i = k_i + O_i$, where $O_i = 1$ if the observed event was of type $i$ and 0 otherwise, the new spike is $\tilde{s}_i^{\text{new}} = 0$ if $N_i = 0$ and $\tilde{s}_i^{\text{new}} \sim \Gamma(S_i^\alpha N_i, 1/S_i^\alpha)$ otherwise. On the root lineage and on sampled-ancestor branches, new values are drawn from the pseudo-prior $\Gamma(2, \frac{1}{2})$.

Because the proposal density equals the prior density, the log Hastings ratio is $\log p(\tilde{s}^{\text{old}}) - \log p(\tilde{s}^{\text{new}})$, which cancels the prior ratio and leaves an acceptance probability that depends only on the likelihood ratio.

### S5 Simulation studies

#### S5.1 Validation of spike-prior sampling

To validate the implementation of the branch spike prior and of the proposals, we compared the marginal distributions of latent spikes obtained by MCMC sampling from the prior (without data) with those obtained by direct simulation on the same fixed tree with all other parameters fixed. The tree has three sampled taxa, one of which is a sampled ancestor.

The direct simulation computes the expected number of hidden branching events on each branch (for each type in the multi-type case), draws the number of events from a Poisson distribution, and draws the spike from a Gamma distribution whose shape is determined by the number of events, or sets it to zero if no event occurs. The two methods yield closely matching marginal distributions for single- and multi-type models (figure S1).

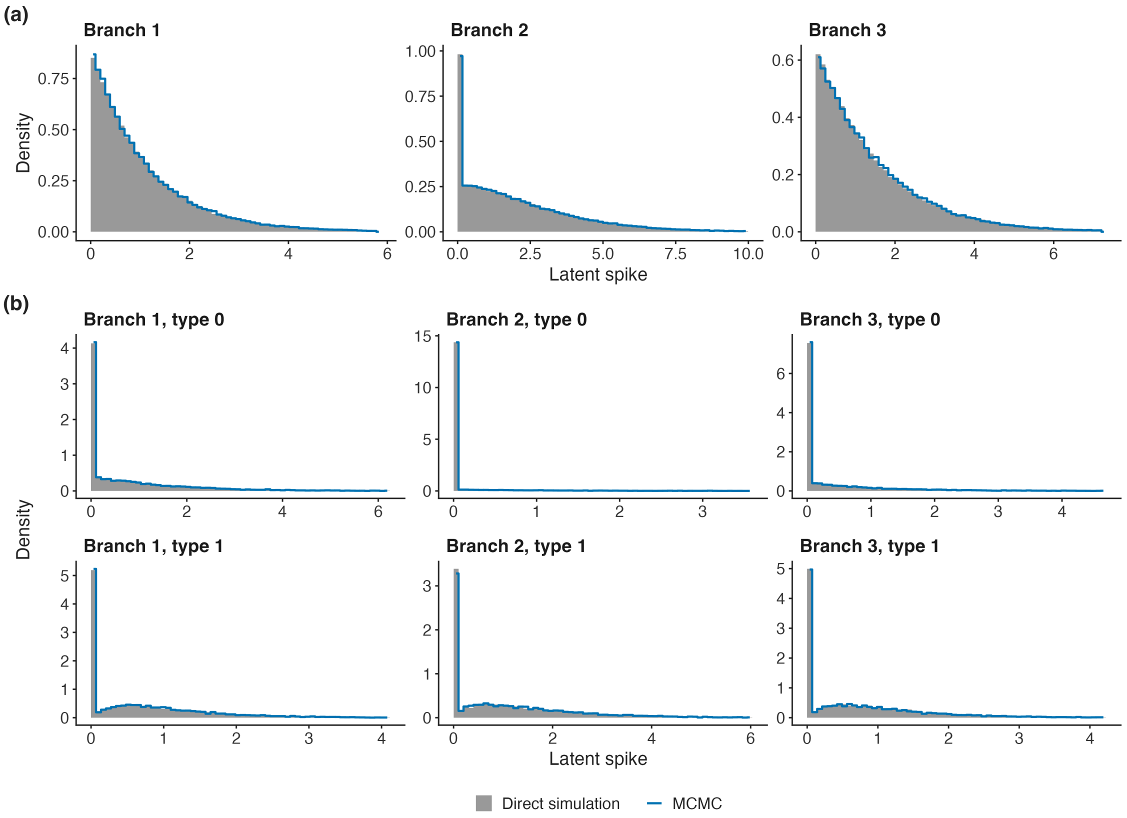


**Figure S1:** Marginal distributions of latent spikes on three branches under direct simulation (grey) and MCMC sampling from the spike prior (blue). (a) Single-type model. (b) Multi-type model, spikes of types 0 and 1 on each branch. The upper 0.5% of each distribution is omitted for display.

#### S5.2 Comparison with exact forward simulations

To validate the multi-type spike distribution of equation (S3) and the numerical integration of the expected number of hidden events, we simulated 1,000 two-type birth–death–migration trees forward in time with a custom simulator that records the time, type and lineage of every branching and migration event, including those on lineages that leave no sampled descendants. Lineages sampled through time were removed on sampling (removal probability one), so these trees contain no sampled ancestors and complement the sampled-ancestor tree of the previous section.

True spikes were drawn from Gamma distributions using the exact number of observed and hidden branching events of each type on each branch. On the same trees, we then integrated the master equations along each branch to obtain the type probabilities at the observed branching event and the expected numbers of hidden events, drew the type of the observed event and the numbers of hidden events, and drew spikes from the implied Gamma distributions. Entries for the root lineage, which carries no spike, were excluded from both sets; zero spikes on other branches, which arise when a type has no branching event on a branch, were retained.

The two sets of spikes had similar means, variances and proportions of zero spikes: means differed by at most 2.5%, variances by at most 5.7% of the simulated values and the proportion of zero spikes by at most 0.12 percentage points (table S2). Their densities overlap closely, and the quantile–quantile plots lie along the line of equality (figure S2). Entries from the same tree are dependent, so the differences between the two sets (implementation minus direct simulation) are given with 95% bootstrap intervals obtained by resampling whole trees.

**Table S2:** Moments of branch spikes from exact forward simulation and from the model implementation, over 1,000 simulated trees. The difference is the implementation minus the direct simulation, with a 95% bootstrap interval from resampling trees.

| Type | Method | Mean | Variance | Zero spikes (%) |
|---|---|---:|---:|---:|
| Type 0 | Direct simulation | 1.019 | 1.332 | 12.1 |
| Type 0 | Implementation | 1.017 | 1.330 | 11.9 |
| Type 0 | Difference | −0.0017 [−0.0093, 0.0062] | −0.0016 [−0.029, 0.026] | −0.12 [−0.22, −0.030] |
| Type 1 | Direct simulation | 0.135 | 0.272 | 87.5 |
| Type 1 | Implementation | 0.131 | 0.256 | 87.4 |
| Type 1 | Difference | −0.0033 [−0.0063, −0.00050] | −0.015 [−0.028, −0.0036] | −0.10 [−0.21, −0.0075] |

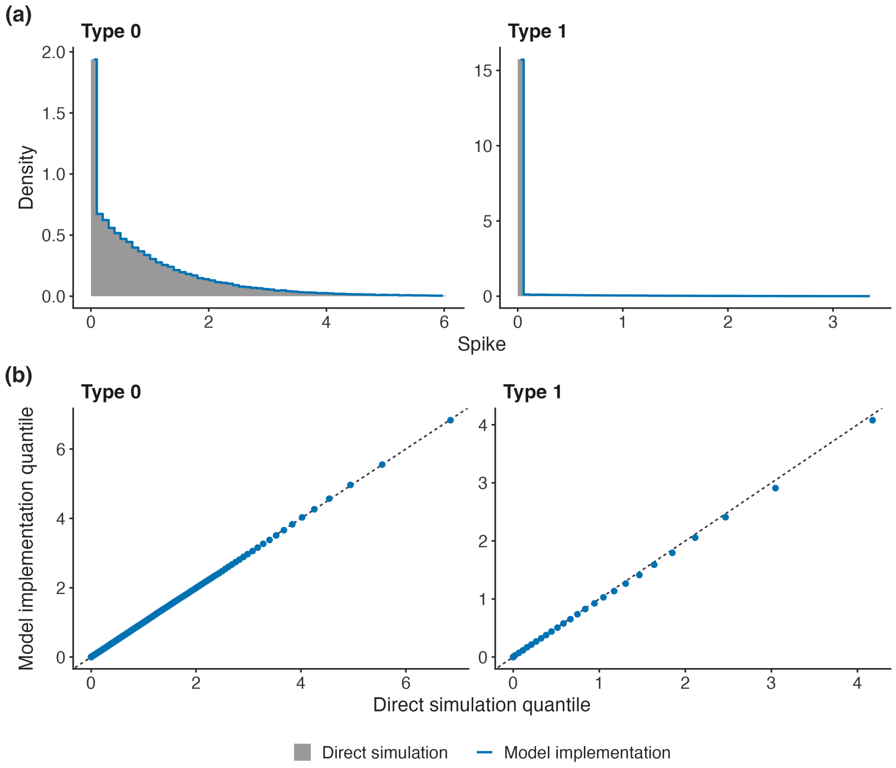


**Figure S2:** Spikes from exact forward simulation of multi-type trees (grey) and from the model implementation on the same trees (blue). (a) Distributions for each type; the upper 0.5% is omitted for display. (b) Quantile–quantile plots; the dashed line marks equality.

##### S5.3 Calibration studies

We assessed calibration [12, 13] for the single-type skyline model and the multi-type model. When parameters are drawn from the prior and data are simulated and analysed under the same model, the true values should fall inside the $x\%$ highest posterior density (HPD) intervals in about $x\%$ of replicates; systematic departures would reveal implementation errors or inadequate MCMC sampling. For each replicate, parameters were drawn from the priors in tables S3 and S4. A tree was then simulated forward in time with ReMASTER [14] from origin $T = 3.0$ to the present. Sampled lineages were not removed (removal probability zero), so the trees can contain sampled ancestors. For the single-type model, rates changed at $t = 1.5$; for the multi-type model, the origin type was drawn uniformly from the two types. Trees were conditioned to have 45 to 125 sampled tips, at least five of them sampled through time and at least two extant (of each type, in the multi-type case), and trees with a sampled ancestor on the root lineage were rejected.

Branch rates were drawn from a log-normal distribution with mean one, and spikes were drawn from the model's spike prior (section S2.3): the number of hidden events on each branch from its Poisson distribution and the spike from the corresponding Gamma distribution. In the multi-type model these true spikes therefore follow the Poisson approximation, unlike the exact event histories of the previous section, so the study assesses inference under the model as specified. A 2,500-site nucleotide alignment was simulated under HKY+$\Gamma_4$ with branch distances given by equation (S9), with $M = 1$ in the single-type model.

The process origin and extant sampling probabilities were held at their true values during inference. Inference ran for $5 \times 10^7$ iterations in BEAST 2, initialised at the true tree and parameter values to reduce initial transients, with the first 10% of samples discarded. Replicates with at least 4,500 retained samples were used, up to 100 per model.

**Table S3:** Priors used for simulation and inference in the single-type skyline calibration study.

| Parameter | Prior |
| --- | --- |
| Net diversification rate $\lambda_k - \mu_k$, shared by both epochs | LogNormal(mean = 0.4, $\sigma_{\log} = 0.4$)[1] + 1.0 |
| Death rate $\mu_k$ (per epoch) | LogNormal(mean = 0.8, $\sigma_{\log} = 0.4$)[1] |
| Sampling proportion $\psi_k/(\psi_k + \mu_k)$ (per epoch) | Beta($\alpha = 9, \beta = 15$) |
| Spike mean $S^{\mu}$ | LogNormal(mean = 0.05, $\sigma_{\log} = 0.5$)[1] |
| Spike shape $S^{\alpha}$ | LogNormal(mean = 2.0, $\sigma_{\log} = 0.5$)[1], bounded to $[0.2, 10]$ |
| Relaxed clock mean $\omega$ | Gamma(shape = 10, scale = 0.01) |
| Relaxed clock standard deviation $\sigma_r$ | Gamma(shape = 5, scale = 0.05) |
| HKY transition/transversion ratio $\kappa$ | Exponential(mean = 5.0) |
| Gamma site-rate shape $\alpha$ | Exponential(mean = 1.0) |

[1] For log-normal distributions, mean is the expectation in real space and $\sigma_{\log}$ the standard deviation in log space.

**Table S4:** Priors used for simulation and inference in the multi-type calibration study. Subscripts $i$ and $j$ index types.

| Parameter | Prior |
| --- | --- |
| Net diversification rate $\lambda_i - \mu_i$, shared by both types | LogNormal(mean $= 0.4,\ \sigma_{\log} = 0.4$)[1] $+ 1.0$ |
| Death rate $\mu_i$ | LogNormal(mean $= 0.8,\ \sigma_{\log} = 0.4$)[1] |
| Sampling proportion $\psi_i/(\psi_i + \mu_i)$ | Beta($\alpha = 9, \beta = 15$) |
| Migration rate $m_{ij}$ | Uniform($0.3, 1.5$) |
| Spike mean $S_i^{\mu}$ | LogNormal(mean $= 0.05,\ \sigma_{\log} = 0.5$)[1] |
| Spike shape $S_i^{\alpha}$ | LogNormal(mean $= 2.0,\ \sigma_{\log} = 0.5$)[1], bounded to $[0.2, 10]$ |
| Relaxed clock mean $\omega$ | Gamma(shape $= 10$, scale $= 0.01$) |
| Relaxed clock standard deviation $\sigma_r$ | Gamma(shape $= 5$, scale $= 0.05$) |
| HKY transition/transversion ratio $\kappa$ | Exponential(mean $= 5.0$) |
| Gamma site-rate shape $\alpha$ | Exponential(mean $= 1.0$) |

[1] For log-normal distributions, mean is the expectation in real space and $\sigma_{\log}$ the standard deviation in log space.

The 95% HPD intervals contained the true value in 90% to 98% of replicates for every parameter of both models, within the 90–99% range expected from binomial sampling error with 100 replicates, and empirical coverage tracked the nominal probability content of the intervals (table S5, figures S4–S7). Table S5 also gives the error and bias of the posterior median for every parameter.

Correct coverage indicates a valid implementation, but it does not show that the data inform a parameter, since a posterior identical to the prior is also calibrated. The spike means were, however, well recovered in these simulations: their posterior medians were strongly correlated with the true values (Pearson $r = 0.90$–$0.97$), and the median width of their 95% HPD intervals was only 18–29% of the width of the central 95% interval of the prior. The spike shapes were less precisely estimated, with weaker correlations ($r = 0.72$–$0.84$) and intervals 38–57% as wide as the prior's (figure S3).

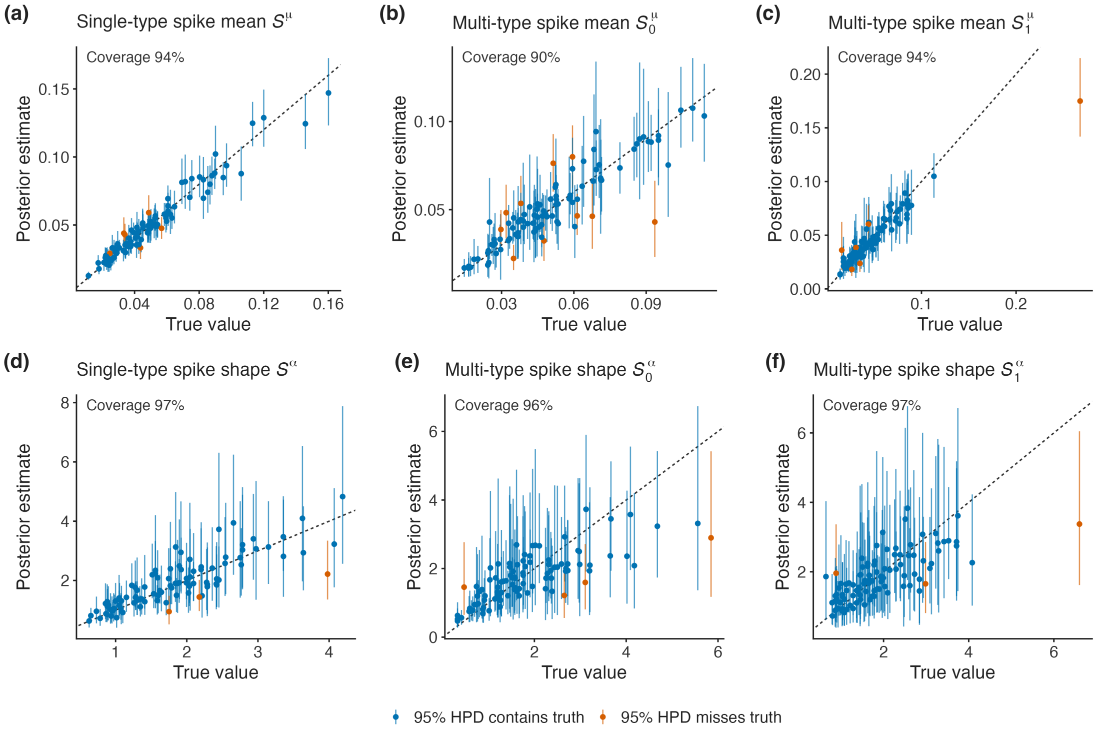


**Figure S3:** Recovery of spike parameters in the calibration study (100 replicates per model). Each point is a replicate, showing the posterior median and 95% HPD interval against the true value; intervals that miss the true value are shown in orange, and the dashed line marks equality. (a) Spike mean of the single-type skyline model; (b, c) spike means of types 0 and 1 in the multi-type model; (d) spike shape of the single-type model; (e, f) spike shapes of types 0 and 1. Coverage is the proportion of 95% HPD intervals containing the true value.

**Table S5:** Calibration study summary: proportion of replicates whose 95% HPD interval contains the true value, and root mean square error (RMSE) and bias of the posterior median. Subscripts index epochs in the single-type model and types in the multi-type model.

| Model | Parameter | Coverage | RMSE | Bias |
| --- | --- | ---: | ---: | ---: |
| Single-type | Net diversification rate $\lambda_k - \mu_k$ | 93% | 0.14 | 0.0011 |
| Single-type | Death rate $\mu_1$ | 95% | 0.26 | −0.030 |
| Single-type | Death rate $\mu_2$ | 93% | 0.20 | −0.013 |
| Single-type | Sampling proportion $\psi_1/(\psi_1 + \mu_1)$ | 94% | 0.080 | 0.00054 |
| Single-type | Sampling proportion $\psi_2/(\psi_2 + \mu_2)$ | 95% | 0.068 | −0.0088 |
| Single-type | Spike mean $S^{\mu}$ | 94% | 0.0061 | 0.000012 |
| Single-type | Spike shape $S^{\alpha}$ | 97% | 0.46 | 0.066 |
| Single-type | Relaxed clock mean $\omega$ | 91% | 0.015 | 0.00032 |
| Single-type | Relaxed clock SD $\sigma_r$ | 92% | 0.091 | −0.016 |
| Single-type | HKY $\kappa$ | 98% | 0.13 | 0.0039 |
| Single-type | Site-rate shape $\alpha$ | 93% | 0.062 | 0.00068 |
| Single-type | Tree height | 94% | 0.14 | −0.0066 |
| Single-type | Tree length | 97% | 2.1 | −0.10 |
| Multi-type | Net diversification rate $\lambda_i - \mu_i$ | 90% | 0.15 | −0.028 |
| Multi-type | Death rate $\mu_0$ | 94% | 0.23 | −0.023 |
| Multi-type | Death rate $\mu_1$ | 94% | 0.25 | −0.058 |
| Multi-type | Sampling proportion $\psi_0/(\psi_0 + \mu_0)$ | 95% | 0.071 | −0.011 |
| Multi-type | Sampling proportion $\psi_1/(\psi_1 + \mu_1)$ | 95% | 0.069 | 0.0078 |
| Multi-type | Migration rate $m_{01}$ | 96% | 0.23 | 0.015 |
| Multi-type | Migration rate $m_{10}$ | 97% | 0.21 | −0.0031 |
| Multi-type | Spike mean $S_0^{\mu}$ | 90% | 0.010 | 0.00037 |
| Multi-type | Spike mean $S_1^{\mu}$ | 94% | 0.012 | −0.0012 |
| Multi-type | Spike shape $S_0^{\alpha}$ | 96% | 0.71 | −0.12 |
| Multi-type | Spike shape $S_1^{\alpha}$ | 97% | 0.65 | −0.069 |
| Multi-type | Relaxed clock mean $\omega$ | 94% | 0.012 | −0.0016 |
| Multi-type | Relaxed clock SD $\sigma_r$ | 93% | 0.089 | −0.011 |
| Multi-type | HKY $\kappa$ | 93% | 0.11 | −0.013 |
| Multi-type | Site-rate shape $\alpha$ | 95% | 0.053 | 0.0014 |
| Multi-type | Tree height | 97% | 0.16 | −0.020 |
| Multi-type | Tree length | 97% | 2.0 | −0.25 |

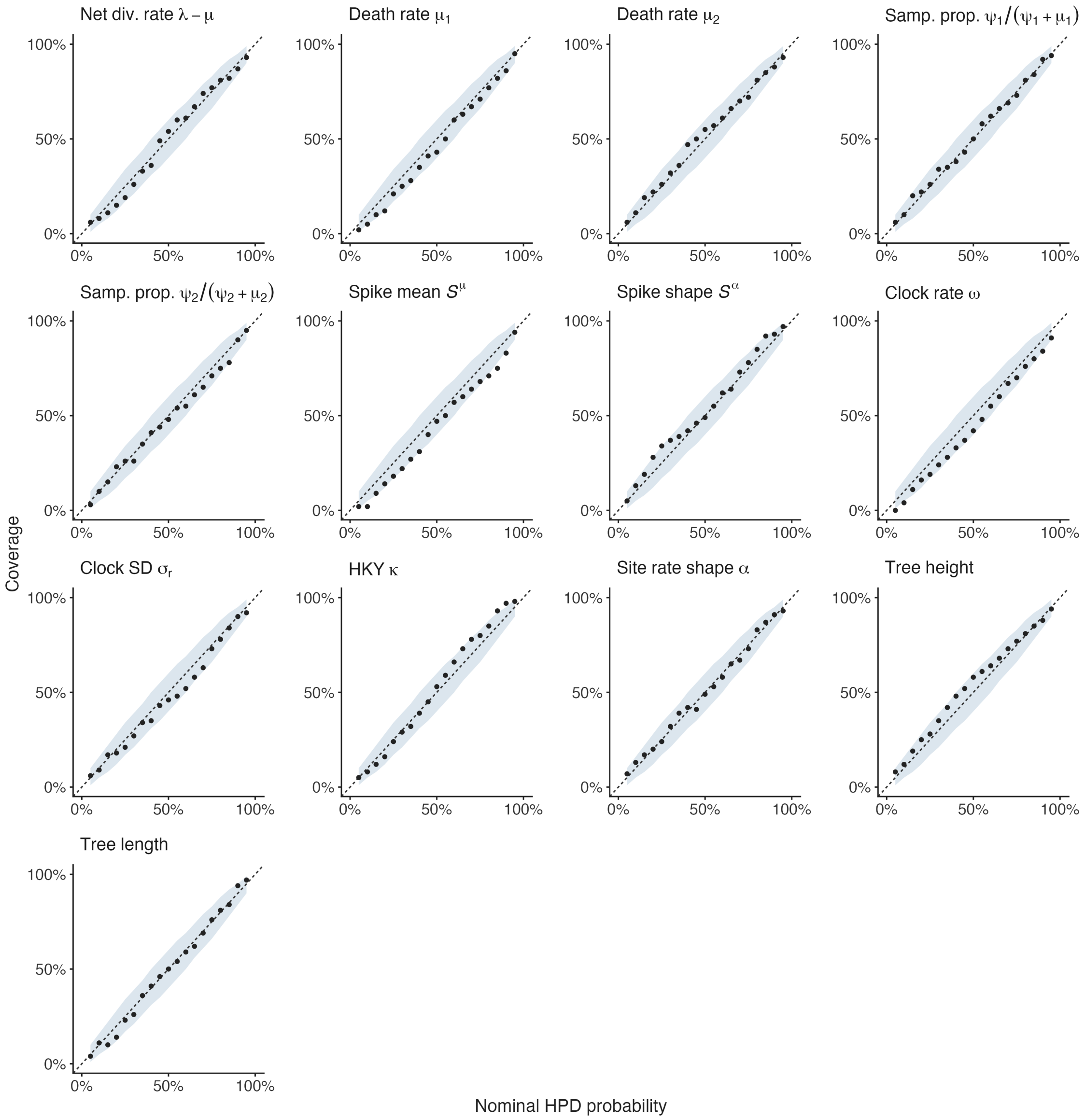


**Figure S4:** Coverage of HPD intervals with increasing nominal probability content in the single-type calibration study. The dashed line marks nominal coverage and the shaded band the central 95% range expected for 100 replicates under perfect calibration.

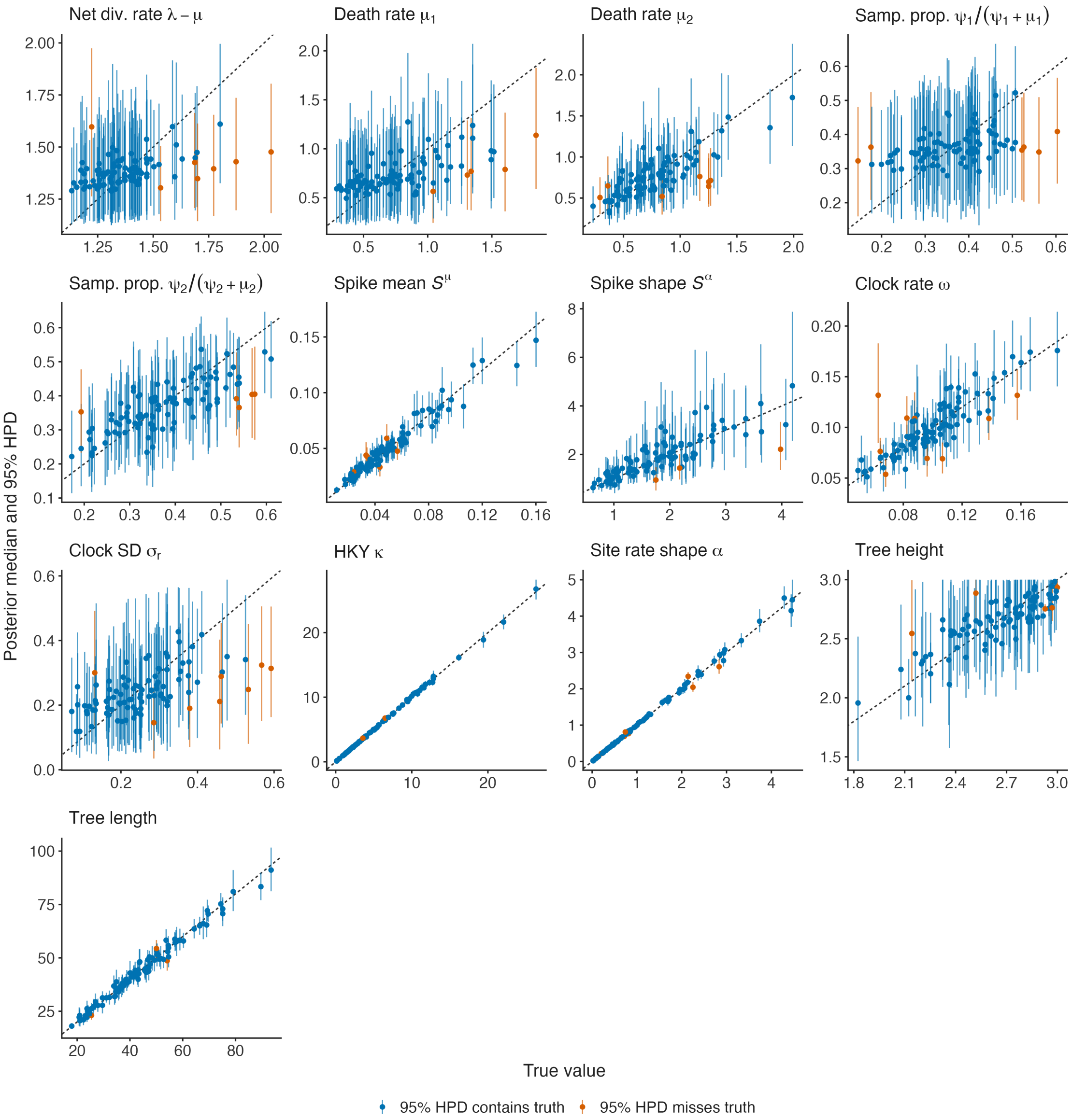


**Figure S5:** Posterior median and 95% HPD interval against the true value for each replicate of the single-type calibration study. Intervals that miss the true value are shown in orange; the dashed line marks equality.

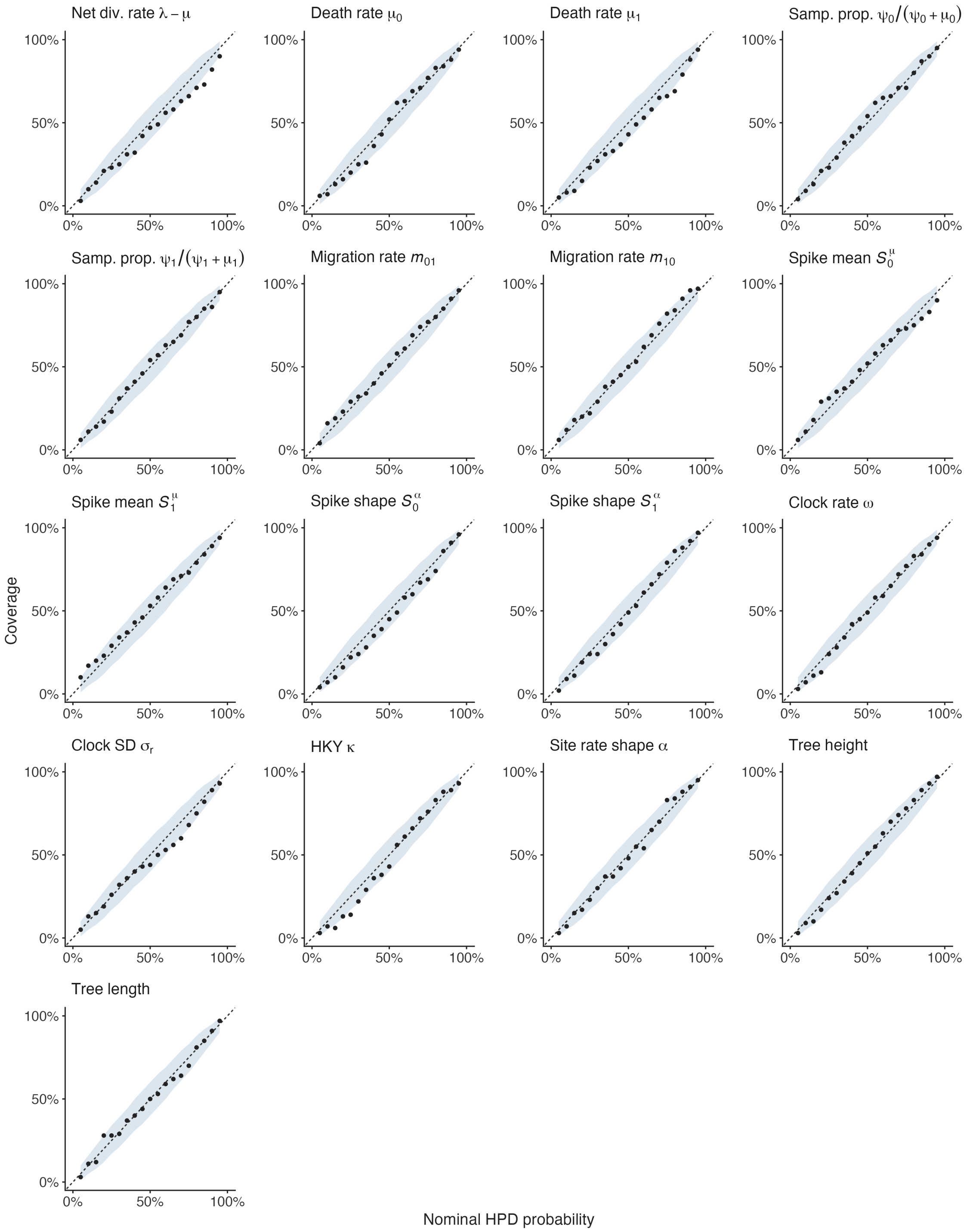



**Figure S6:** Coverage of HPD intervals with increasing nominal probability content in the multi-type calibration study, as in figure S4.

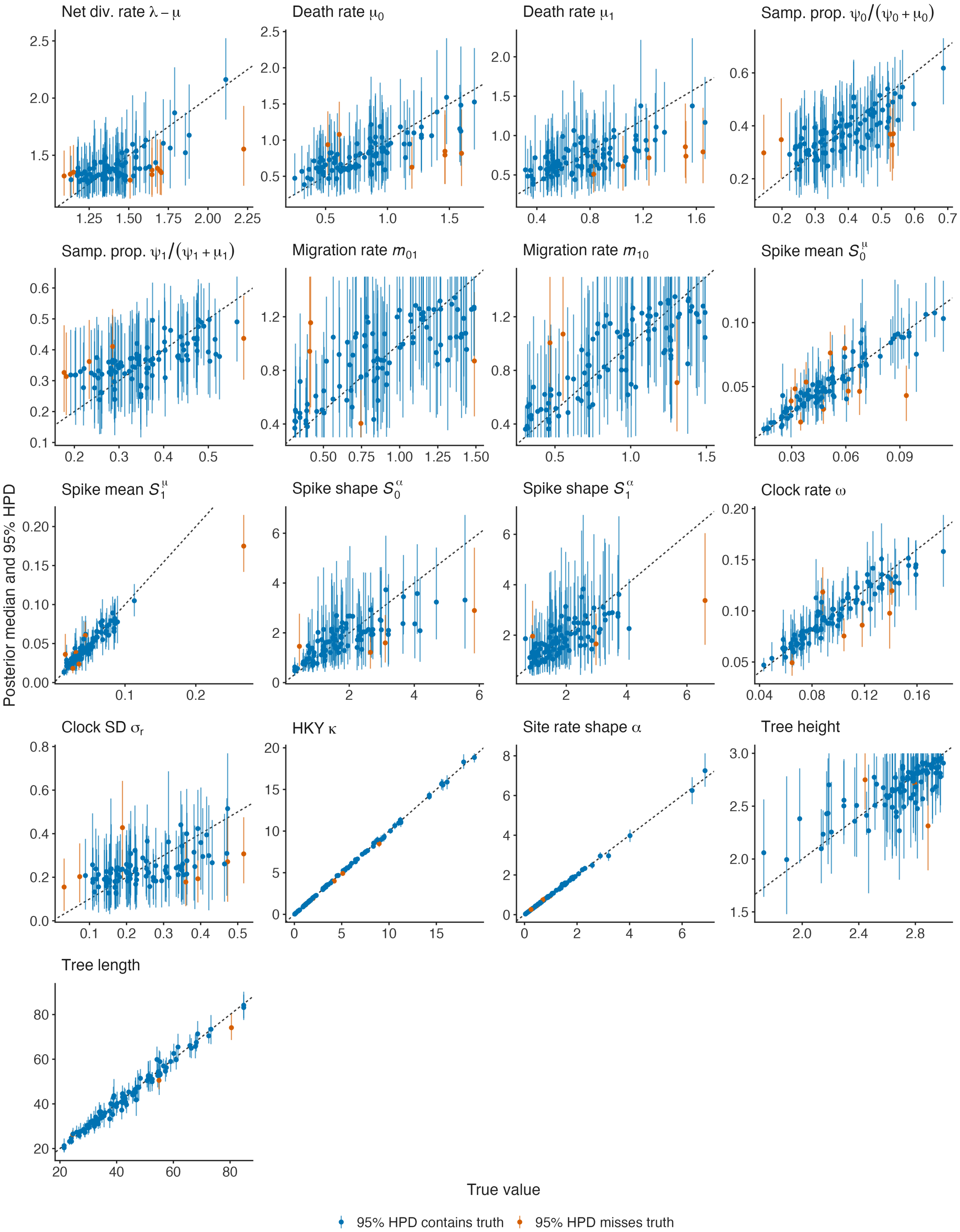


**Figure S7:** Posterior median and 95% HPD interval against the true value for each replicate of the multi-type calibration study, as in figure S5.

### S6 Indo-European analysis

#### S6.1 Data and substitution model

We used the IE-CoR dataset and analysis setup of Heggarty *et al.* [15]: their 161 languages, cognate coding, sampled-ancestor fossilised birth–death tree prior, tip-date calibrations, site partitions and binary covarion substitution model [16], which are documented in their supplementary materials. The one change to their substitution model is that partition-specific rates are weighted by the number of meanings in each partition, following King [17], rather than by the number of cognate sets.

#### S6.2 Terrain classification

Language locations are the reference points of IE-CoR [15], each documented there with a justification of the location chosen; two languages are exceptions. The IE-CoR point for Brazilian Portuguese lies in the Atlantic off Portugal, placed there for map display, and was moved to São Paulo. The point for Tocharian A lies in the mountains midway between the two areas where its texts were found and was moved to Karashahr (Agni), next to Šorčuq.

For each language we took the 90th percentile of the EarthEnv Vector Ruggedness Measure at 1 km resolution [18, 19] within a buffer of 25 km (main analysis) or 50 km, computed in an equal-area Mollweide projection, and clustered these values with optimal one-dimensional $k$-means [`Ckmeans.1d.dp`; 20] with $k = 2$ or $k = 3$. With a 25 km buffer and $k = 2$, 140 languages were classed as Low and 21 as High; with a 50 km buffer, 132 and 29.

#### S6.3 Model configuration

We fitted a two-type extension of the sampled-ancestor fossilised birth–death prior of Heggarty *et al.* [15] in BDMM-Prime [2], with terrain class as the type. Tip types were fixed and the types of internal nodes were integrated over. The process started in the Low class, in the Low or Medium class with equal probability in the three-class analysis, and in either class with equal probability in the analysis without internal node calibrations. This fixes the type at the origin of the process; the types of the root and of every other internal node are inferred. Table S6 lists the priors.

Under the shrinkage prior used as a sensitivity analysis, $S^{\mu}_{\text{Low}}$ keeps the prior of table S6 and $\log(S^{\mu}_{\text{High}}/S^{\mu}_{\text{Low}}) \sim \mathcal{N}(0, 0.5^2)$ with a fixed standard deviation. In the three-class analysis, the Low and Medium classes share their net diversification rate and turnover, whereas spike means, spike shapes and migration rates are free for all three classes. The BEAST 2 configuration files in the archived code give the complete model specification, including all proposals.

**Table S6:** Priors for the empirical analysis. $i$ indexes the terrain classes. Time is measured in thousands of years; diversification and migration rates are per thousand years, the clock mean is evolutionary distance per thousand years, and spike means are evolutionary distances per branching event.

| Parameter | Prior |
| --- | --- |
| Net diversification rate $\lambda_i - \mu_i$ | LogNormal(mean $= 0.5$, $\sigma_{\log} = 1$)[1], independently per type |
| Turnover $\mu_i/\lambda_i$ | LogNormal(mean $= 0.5$, $\sigma_{\log} = 1$)[1], independently per type, truncated to $(0, 1)$: with positive net diversification, turnover of one makes the implied rates undefined and values above one make them negative |
| Migration rates between types | Exponential(mean $= 0.5$), excluding zero |
| Extant sampling probability $\rho$ | Fixed at 0.2 (109 of the 161 taxa are extant, of about 500 extant Indo-European languages; [15]) |
| Type at the origin | Low (two classes); Low or Medium, each with probability 0.5 (three classes); Low or High, each with probability 0.5 (no internal node calibrations) |
| Sampling proportion of historical languages | Beta($\alpha = 2$, $\beta = 20$); between the two epoch boundaries below, and zero outside them |
| Sampling-epoch boundaries (kyr) | Uniform(0.02, 0.06) and Uniform(3.0, 5.5) |
| Relaxed clock mean $\omega$ | LogNormal(mean $= 0.005$, $\sigma_{\log} = 0.5$)[1] |
| Relaxed clock standard deviation $\sigma_r$ | Gamma(shape $= 25$, scale $= 0.02$) |
| Spike mean $S_i^{\mu}$ | LogNormal(mean $= 0.001$, $\sigma_{\log} = 0.6$)[1], independently per type |
| Spike shape $S_i^{\alpha}$ | LogNormal(mean $= 2.0$, $\sigma_{\log} = 0.5$)[1], independently per type, bounded to $[0.2, 10]$ |

[1] For log-normal distributions, mean is the expectation in real space and $\sigma_{\log}$ the standard deviation in log space.

#### S6.4 Divergence-time calibrations

In addition to the tip-date calibrations of Heggarty *et al.* [15], we placed log-normal priors on the ages of two internal nodes, informed by the population history inferred from ancient DNA by Lazaridis *et al.* [21]. We used calibration windows for the split between Anatolian and the rest of the family (4400–4000 BCE) and the first split within the remaining languages (3700–3300 BCE; table S7). Relating population-history dates to linguistic splits is a modelling assumption, and we therefore repeated the analysis without them. Log-normal rather than uniform priors avoid hard boundaries that impede mixing.

**Table S7:** Internal node-age calibrations. Ages are in thousands of years before 2000 CE. Unlike table S6, the log-normal priors on node age are given by the mean $\mu_{\log}$ and standard deviation $\sigma_{\log}$ of the log age, so that the median age is $e^{\mu_{\log}}$ (6.20 and 5.50 kyr); the last column gives the central 95% interval.

| Calibrated node | Calibration window | $\mu_{\log}$ | $\sigma_{\log}$ | 95% interval (kyr) |
|---|---|---|---|---|
| Anatolian / core Indo-European split (root) | 4400–4000 BCE | 1.8245 | 0.0193 | 5.97–6.44 |
| First split within core Indo-European | 3700–3300 BCE | 1.7047 | 0.0217 | 5.27–5.74 |

#### S6.5 MCMC convergence

Each analysis was run with 12 independent chains, sampled every 20,000 iterations. Logs were truncated at $3 \times 10^8$ iterations, the first 10% of each was removed as burn-in, and chains with at least 5,000 remaining samples were pooled (at least 9 chains per analysis, each $1.1 \times 10^8$ to $2.3 \times 10^8$ iterations long).

Table S8 summarises the chains and convergence diagnostics of every analysis. ESS and $\hat{R}$ were computed for every logged parameter and density (posterior, prior and likelihood) that varied during the run, using the retained chains. Deterministic summaries of the sampled state were not assessed: the number of sampled ancestors, summaries of the branch rates, the proportion of change due to spikes and the posterior probabilities of the start type. For each quantity, $\hat{R}$ used the final $n$ samples from each retained chain, where $n$ was the shortest available series; combined ESS summed the individual-chain ESS over all retained samples.

Every assessed quantity had a combined ESS above 200, and every quantity except one had $\hat{R} < 1.05$. The exception is the switching rate of the binary covarion model in the analysis without lexical data ($\hat{R} = 1.09$, combined ESS 88,651). Without data this parameter follows its Gamma(shape = 0.05, scale = 10) prior. Because the likelihood is not evaluated, its marginal posterior is this prior by construction, and $\hat{R}$ measures how well the chains represent this known distribution. On a log scale the prior density is nearly flat between the lower bound of $10^{-4}$ and about 10, so the scale proposal, which changes the parameter on a log scale, moves slowly across a range of five orders of magnitude; some chains remained near the lower bound while others spent long periods in the upper tail, so the chains had not mixed over the range of the prior. Without data this parameter is independent of all other parameters; it does not enter any of the ratios or differences we report, and converged in every analysis with the lexical data ($\hat{R} \leq 1.001$).

**Table S8:** MCMC chains and convergence. Chains: number of chains used (chains with fewer than 5,000 samples after 10% burn-in were excluded); samples: pooled post-burn-in samples; parameters: logged quantities assessed; $\hat{R}$: largest potential scale reduction factor; ESS: smallest combined effective sample size. The three-class analysis has more parameters because of its third type; without lexical data the likelihood is constant and is not assessed.

| Analysis | Chains | Samples | Parameters | Max. $\hat{R}$ | Min. ESS |
| --- | ---: | ---: | ---: | ---: | ---: |
| Main analysis | 10 | 75,343 | 33 | 1.016 | 1,003 |
| 50 km buffer | 11 | 86,223 | 33 | 1.009 | 937 |
| Three terrain classes | 12 | 98,047 | 41 | 1.014 | 902 |
| No internal node calibrations | 12 | 92,467 | 33 | 1.009 | 1,480 |
| Shrinkage prior on spike-mean ratio | 10 | 89,779 | 33 | 1.047 | 340 |
| Relaxed clock without spikes | 11 | 101,019 | 33 | 1.007 | 5,649 |
| Permuted terrain labels | 11 | 100,515 | 33 | 1.023 | 668 |
| Permuted labels, shrinkage prior | 9 | 67,206 | 33 | 1.023 | 2,042 |
| Without lexical data | 11 | 91,223 | 32 | 1.088 | 810 |

#### S6.6 Posterior distributions in the main analysis

Figure S8 shows the posterior distributions of the spike mean, turnover and net diversification rate of each terrain class in the main analysis.

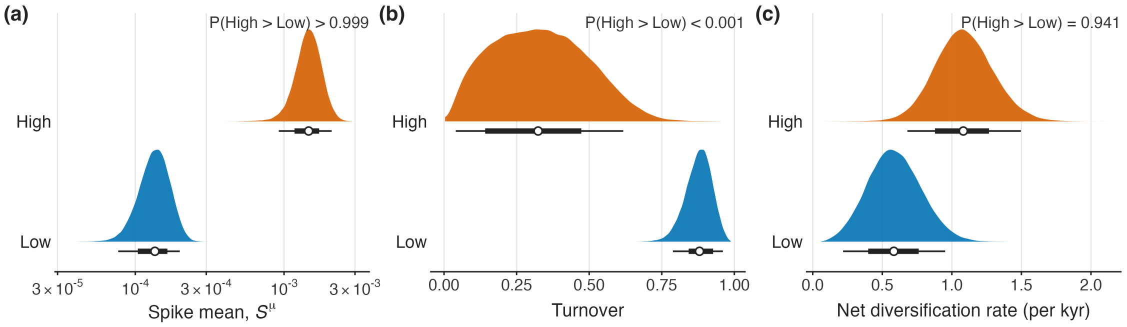


**Figure S8:** Posterior distributions of (a) the spike mean, (b) turnover and (c) net diversification rate for Low- and High-ruggedness lineages in the main analysis. Below each density, the point marks the posterior median and the thick and thin bars the 66% and 95% HPD intervals. $P(\text{High} > \text{Low})$ is the posterior probability that the High-ruggedness value is larger.

#### S6.7 Sensitivity analyses and controls

Table S9 gives the High-versus-Low ratio of spike means and the differences in turnover and net diversification rate for every analysis shown in figure 4 of the main text. The analysis without lexical data samples from the priors and from the tree prior, which retains the tip types, tip ages and node calibrations; the spike parameters are informed only by the lexical data and so revert to their priors, whereas turnover and net diversification remain informed by the tree prior. Turnover is already lower in the High class without lexical data, by a difference close to that of the main analysis.

Under three terrain classes, posterior median spike means increase with ruggedness, although the Medium/Low ratio is less certain than the High/Medium ratio and its 95% HPD interval includes one (table S10, figure S9).

**Table S9:** High-versus-Low comparisons in all analyses: ratio of spike means, and differences in turnover and net diversification rate (High minus Low), each with posterior median, 95% HPD interval and $P(\text{High} > \text{Low})$. For three terrain classes, the High and Low classes are compared (Low and Medium share turnover and net diversification rate).

| | Spike-mean ratio | | Turnover difference | | Net div. difference | |
|---|---|---|---|---|---|---|
| Analysis | Median [95% HPD] | $P$ | Median [95% HPD] | $P$ | Median [95% HPD] | $P$ |
| Main analysis | 10.7 [6.49, 16.4] | $> 0.999$ | −0.551 [−0.843, −0.243] | $< 0.001$ | 0.498 [−0.127, 1.12] | 0.941 |
| 50 km buffer | 8.68 [5.22, 13.3] | $> 0.999$ | −0.407 [−0.726, −0.114] | 0.004 | 0.303 [−0.333, 0.914] | 0.825 |
| Three terrain classes | 11.0 [6.75, 16.8] | $> 0.999$ | −0.558 [−0.852, −0.256] | $< 0.001$ | 0.669 [0.0412, 1.29] | 0.981 |
| No internal node calibrations | 8.26 [4.56, 13.1] | $> 0.999$ | −0.317 [−0.762, 0.00239] | 0.021 | 0.219 [−0.331, 0.795] | 0.781 |
| Shrinkage prior on spike-mean ratio | 7.26 [1.80, 10.9] | 0.994 | −0.464 [−0.817, −0.118] | 0.008 | 0.457 [−0.235, 1.13] | 0.900 |
| Relaxed clock without spikes | — | — | −0.623 [−0.898, −0.180] | 0.003 | 0.239 [−0.357, 0.829] | 0.788 |
| Permuted terrain labels | 7.25 [2.36, 12.3] | $> 0.999$ | −0.225 [−0.468, 0.133] | 0.123 | 0.0817 [−0.764, 0.828] | 0.575 |
| Permuted labels, shrinkage prior | 1.42 [0.380, 3.06] | 0.782 | 0.0436 [−0.258, 0.229] | 0.639 | −0.324 [−0.904, 0.600] | 0.227 |
| Without lexical data | 1.00 [0.0644, 4.07] | 0.500 | −0.502 [−0.856, −0.0912] | 0.015 | −0.596 [−1.10, 0.147] | 0.067 |

**Table S10:** Ratios of spike means between terrain classes in the three-class analysis.

| Ratio | Median [95% HPD] | $P(\text{ratio} > 1)$ |
|---|---|---|
| High/Low | 11.0 [6.75, 16.8] | $> 0.999$ |
| Medium/Low | 1.63 [0.932, 2.53] | 0.975 |
| High/Medium | 6.79 [3.64, 10.9] | $> 0.999$ |

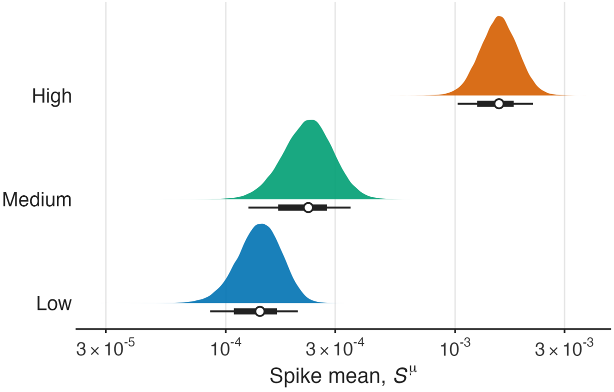


**Figure S9:** Posterior spike means for Low-, Medium- and High-ruggedness lineages in the three-class analysis. Below each density, the point marks the posterior median and the thick and thin bars the 66% and 95% HPD intervals.

Table S11 gives the proportion of total evolutionary distance attributed to spikes. Its posterior median is 0.50 [0.16, 0.86] without lexical data and 0.64 [0.44, 0.84] with them, and ranges from 0.26 to 0.70 across the analyses with lexical data. This division between gradual and punctuated change depends on the priors on the spike means and clock rate, so we do not interpret its absolute value. The between-class ratio addresses a different question: whether mean burst size differs between terrain classes. Its median is near one without lexical data and exceeds one in analyses with observed terrain labels, including under shrinkage, although the estimated magnitude is prior-sensitive (table S9).

**Table S11:** Proportion of the total evolutionary distance attributed to spikes, overall and by the type of the spikes, with posterior median and 95% HPD interval. For three terrain classes, the Medium class is not shown. The relaxed clock without spikes is omitted.

| Analysis | Total | Low-type spikes | High-type spikes |
|---|---:|---:|---:|
| Main analysis | 0.64 [0.44, 0.84] | 0.24 [0.14, 0.34] | 0.40 [0.27, 0.52] |
| 50 km buffer | 0.67 [0.43, 0.86] | 0.26 [0.15, 0.36] | 0.41 [0.24, 0.53] |
| Three terrain classes | 0.70 [0.54, 0.87] | 0.18 [0.11, 0.26] | 0.41 [0.30, 0.50] |
| No internal node calibrations | 0.59 [0.40, 0.78] | 0.28 [0.17, 0.41] | 0.30 [0.18, 0.41] |
| Shrinkage prior on spike-mean ratio | 0.65 [0.22, 0.87] | 0.27 [0.16, 0.38] | 0.38 [0.021, 0.50] |
| Permuted terrain labels | 0.53 [0.26, 0.78] | 0.23 [0.13, 0.35] | 0.30 [0.071, 0.46] |
| Permuted labels, shrinkage prior | 0.26 [0.15, 0.39] | 0.22 [0.13, 0.32] | 0.041 [0.0055, 0.11] |
| Without lexical data | 0.50 [0.16, 0.86] | 0.49 [0.14, 0.84] | 0.0064 [0, 0.045] |
